# *Methylobacterium palousense* sp. nov. *and Methylobacterium bryoriae* sp. nov., isolated from the lichen and soil of a temperate conifer forest

**DOI:** 10.64898/2026.12.16.774560

**Authors:** Noah M. Arts, Keaton J. Adams, Lon M. Chubiz, Christopher J. Marx, Alexander B. Alleman

**Affiliations:** Department of Biological Sciences, University of Idaho, Moscow, ID, USA; Department of Biology, University of Missouri-St. Louis, St. Louis, MO, USA; Natural and Environmental Sciences Department, Western Colorado University, Gunnison, CO, USA

## Abstract

Many *Methylobacterium* species have been isolated from flowering plants in agricultural settings, but relatively few have been taken from forest conifers. We isolated methylotrophic bacteria from the soil of a Ponderosa pine (*Pinus ponderosa*) and the lichen of a Western redcedar (*Thuja plicata*) in a mixed conifer forest. Isolates are rod-shaped and can grow on methanol, methylamine, succinate, and malate as sole carbon sources. Additionally, one isolate can grow on the sugar xylose and the aromatic compound vanillic acid. These isolates belong to groups A and D of the genus *Methylobacterium*. Based on a core genome phylogeny, isolates were most closely related to *M. bullatum* and *M. mesophilicum*. The new isolates shared <95% average nucleotide identity (ANI) and <70% digital DNA-DNA hybridization (dDDH) with other *Methylobacterium.* Based on these phylogenetic distinctions and other physiological parameters, we find support that these are two novel species in the genus *Methylobacterium*, for which the names *Methylobacterium palousense* sp. nov. (type strain CM6244 =DSM122948 =INSERT ATCC CULTURE ACCESSON), and *Methylobacterium bryoriae* sp. nov. (type strain CM6246 =DSM122979 =INSERT ATCC CULTURE ACCESSON) are proposed.

## Intro

The genus *Methylobacterium* was first proposed in 1979 by Patt et al[1], [2]. This genus belongs to the family *Methylobacteriaceae* in the class *Alphaproteobacteria. Methylobacterium* are ubiquitous, pink-pigmented, facultatively methylotrophic organisms well known for their symbiotic relationship with plants and their industrial relevance[3], [4]. They are typically stress-tolerant, able to adapt to a variety of niches. These niches include both natural and artificial environments, from soil[5], [6], [7], water[8], [9], [10], and the phyllosphere[11], [12], [13], [14] to air conditioning units[15], [16], radioactive sites[17], [18], [19], and even the international space station[20]. At present, this genus contains 79 formally described species as recorded in the List of Prokaryotic names with Standing in Nomenclature[21].

Previously, due to the unusual amount of diversity within the genus, the genus was split into *Methylorubrum* and *Methylobacterium*[22]. However, the manner of such reclassification has been shown to be taxonomically flawed, resulting in *Methylobacterium* as a paraphyletic group[22], [23], [24], [25]. Today, with no concrete genus boundaries identified, *Methylobacterium* has been split into four sub-genus groups, named A, B, C, and D, where Group C is basal and distinct, while Group B (which contains the former *Methylorubrum*) is more closely related to both A and D[24]. Groups A and D are represented in this study.

*Methylobacterium* play a key role in plant ecosystems, forming mutualistic associations with plants. Many species of *Methylobacterium* live in the phyllosphere, consuming methanol, which is passively released by plants during cell wall remodeling[26]. These bacteria then release phytohormones such as cytokinin and auxins[27], [28] supporting findings that *Methylobacterium* acts as a growth-promoting bacterium[29], [30], [31]. Other species are also known to form nodules in legumes, directly facilitating plant growth through nitrogen fixation, such as *M. nodulans*[32], [33]. Certain species are also relevant in conifer forests, occupying needle surfaces and tissues[34], [35]. Additionally, *Methylobacterium* have been found to promote germination in some pine species[36].

Despite the many microbial ecology studies conducted in conifer forests, the extent of microbial diversity and function within them remain poorly understood. These forests are cyclic environments, generally characterized by cold winters with high precipitation and dry summers, with year-round temperature fluctuations. In addition, the broad latitudinal distribution and overall heterogeneous nature of temperate forests contribute to a variety of niches, microbial and otherwise. These spatial and seasonal factors have been shown to be drivers of microbial diversity using a combination of culture dependent and independent methods[35]. Additionally, priority effects may also contribute to diversity following *de novo* colonization of the phyllosphere after needle flushes, fire, or seasonal changes[35], [37].

Unfortunately, temperate conifer forests are at risk due to climate change. From 2000 CE to the present day, the Western United States has been experiencing the largest drought in 1,200 years[38], [39]. Additionally, wildfires are increasing in frequency and intensity, with little evidence to suggest this trend will change[40], [41]. The combination of increased fire intensity, frequency, and drought creates a new environment to which current forests are not adapted. To understand how the residing microbial community might affect the response to these compounding environmental stressors, a preliminary study was conducted in a temperate coniferous forest to assess the diversity of *Methylobacterium*, chosen due to its stress tolerance and growth promotion capabilities[36], [42], [43], [44], [45]. To this end, we sought to isolate *Methylobacterium spp.* from the soil and phyllosphere, with the hypothesis that novel species would be present. From this study, four collected isolates were found to belong to two new undescribed taxa.

## Materials and Methods

### Collection and Isolation

Soil and phyllosphere samples were collected at two sites, Big Meadow (46.801°, -116.813°) and P-pine (46.834°, -116.736°), at the University of Idaho Experimental Forest. The Big Meadow site was a stand of *Thuja plicata* (Western Redcedar), while the P-pine site was a stand of *Pinus ponderosa* (Ponderosa Pine). All samples were collected using gloved hands and metal implements, both sterilized with 70% ethanol. Lichen and needle samples were collected in sterile 50 mL conical tubes, and soil samples in 15 mL conical tubes. Environmental controls were taken by leaving a 50 mL tube with 10 mL of *Methylobacterium* piparazine-*N*,*N*’-bis(2-ethanesulfonic acid) (MP) buffer[46] open at each site. Samples were then stored at 4 °C prior to processing.

Approximately 1 g of soil from the P-pine site was sterilely weighed and suspended in 1 mL of MP and vortexed for 10 minutes. This solution was used to create a dilution series, which was then spread on a selective medium. The media used was MP, mixed with 15 g/L Difco Agar (Fischer Scientific), and 125 mM methanol as the sole carbon source. Trimethoprim was added at 10 µg/mL to prevent the growth of type I methylotrophs, and 50 µg/mL cycloheximide (both previously dissolved in 100% dimethylsulfoxide [DMSO]) was also added to prevent fungal growth. Additionally, we added 1x RPMI 1640 vitamin solution (Sigma-Aldrich) in an attempt to allow non-prototrophic organisms to grow.

Needle samples from P-pine and Big Meadow, along with samples of lichen (*Bryoria fuscescens*) from the P-pine site, were vortexed for 10 minutes with 10 mL of MP buffer and sterile glass beating beads. These were likewise spread on agar plates of the same composition used for soil isolation.

Plates were incubated at 30 °C for 1 week or until pink colonies became visible. Plates were then refrigerated for 1 day to enhance the pink color of colonies, allowing easier identification. Single colonies were then picked and streaked a total of three times to ensure an isogenic population. Final colonies were cultured in a liquid media containing 3.75 mM sodium succinate and 1x RPMI. DMSO was added to 8% before freezing at -80 °C for later use.

### DNA extraction and sequencing

DNA for whole-genome sequencing was extracted using the ZymoBIOMICS DNA Miniprep kit. Samples were bead-beaten in the supplied tubes for 20 minutes in a Vortex Genie with the TuboMix tube attachment. Hybrid whole genome sequencing was performed by Plasmidsaurus using Oxford Nanopore Technology (ONT, R10.4.1) and Illumina NextSeq 2000 with custom analysis and annotation. This produced a combination of ONT and Illumina reads, which were assembled into a polished and annotated genome using Filtlong v0.2.1, Miniasm v0.3, Flye v2.9.1, Medaka v1.8.0, Polypolish v0.6.0, and Bakta v1.6.1 (quality assessed using CheckM v1.2.2). Quast v5.2.0 was later used to check assembly quality and summarize assembly statistics[47]. Genomes were also annotated with PGAP during submission to the NCBI database.

### Phylogenetics and genomic analysis

ANI was calculated using FastANI[48] and an existing dataset from Leducq et. al.[24]. Data wrangling and heatmap creation were done using pheatmap v1.0.13[49] and tidyverse v2.0.0. Digital DNA-DNA hybridization was done using the Genome-to-Genome Distance Calculator 3.0 (GGDC)[21], [50] provided by the Leibniz Institute DSMZ. The resulting hybridization values were determined using equation 2 (*d_4_*) as recommended by DSMZ.

The Bacterial and Viral Bioinformatics Resource Center (BV-BRC) was used for BLAST and similar genome identification via Mash/MinHash. Genomes were also re-annotated using the genome annotation tool (uses RASTtk) before conducting a core genome analysis[51]. A core genome was constructed using Roary v3.12.0[52], [53]. A 90% BLASTp identity threshold was used to select 55 core genes, which were present within ≥90% of all genomes. The core genome phylogeny was determined using IQ-TREE 2 v2.2.5. We used an edge-proportional partition analysis with ModelFinder, ultimately utilizing the models GTR, F, I, G4, and TIM[54], [55]. We performed 2000 bootstrap replicates using ultra-fast bootstrapping (UFboot) and Shimodaira-Hasegawa-like approximate likelihood ratio test (SH-aLRT) and processed the data in R-studio using ggtree[56], [57], [58].

### Physiology

Growth was analyzed using Agilent BioTek Synergy H1 plate readers. All strains were pre-cultured in 3.75 mM succinate from freezer stocks and were allowed to reach the stationary phase before inoculation into 48-well plates. Substrates tested were succinate (3.75 mM), malate (3.75 mM), methanol (15 mM), methylamine (15 mM), and ethanol (7.5 mM). For each test, a single substrate was added to MP media as a sole carbon source. Maximum growth rates were analyzed using the R package growthrates v0.8.5. We used a two-sample Student’s t-test to assess significance. We corrected p-values to minimize the false discovery rate using a Benjamini-Hochberg adjustment.

Measurement of pH tolerance was performed in steps of 1 from pH 4 to 10, in R2A broth (Neogen). Buffers used were 0.1 M citrate (pH 4-5), 0.03 MP (pH 6-7), and 0.1 M Tris (pH 8-10).

Pass/fail growth assays were conducted using minimal media agar plates containing only MP, and the substrate of interest. Strains were pre-cultured in succinate and spread. These were then incubated for 1 week and observed daily for colony formation. Substrates used were D-glucose, D-fructose, D-xylose, D-cellobiose at 0.5 g/L, 5 mM vanillate, and 5 mM benzoate. Controls were 3.75 mM succinate and no carbon plates. *M. extorque*ns PA1 was used as a general control, and *M. nodulans* was used as a control on xylose and vanillate. Vanillate and benzoate stocks were balanced to pH 7 prior to use.

Growth on LB was done in test tubes. OD readings were taken at the start, middle, and end of a two-week growth using a spectrophotometer with a tube attachment. Tubes were also observed visually for growth.

Catalase activity was assessed by placing 1 µL 3% H_2_O_2_ into 5 µL of liquid culture and observing bubbling[20]. Oxidase activity was assessed by placing 1µL of 1% *N*-*N*-dimethyl-*p*-phenylenediamine onto colonies and observed, as described in Shields and Cathcart [59], [60].

Motility was determined using 0.3% semi-solid agar containing 3.75 mM succinate, then observing the formation of a motility halo. Motility was confirmed using wet-mount microscopy. Specifically, 1 uL of culture was placed on a glass slide and a cover slip is laid carefully over the culture and was not pressed down. The slide was then observed under an oil immersion lens. Morphology was assessed via compound microscopy. Biofilm formation was determined by visual inspection of tubes during culturing. Gram-reactions were determined using a classic Gram stain.

Analysis of cellular fatty acids was carried out by DSMZ Services, Leibniz-institut DSMZ – Deutsche Sammlung von Mikroorganismen und Zellkulturen GmbH, Braunchweig, Germany, using flame ionization detection and confirmed with GC-MS, features named using MIDI databases.

## Results

### Collection and Isolation

Four strains of *Methylobacterium* were isolated around a *Pinus Ponderosa* field site, located at the University of Idaho Experimental Forest, a temperate mixed-conifer forest in Northern Idaho. At these sites, we collected phyllosphere and topsoil samples near trees, as well as lichen samples from the horsehair lichen *Bryoria fuscescens*.

With the goal of isolating strains of *Methylobacterium*, we prepared solutions of field samples, which we streaked on a selective media with methanol as the sole carbon source. Colonies were restreaked three times, ensuring isogenic populations. From these samples, we identified four isolates that were unique based on genetic and phenotypic information.

These isolates included the soil-isolated strain CM6241 and three lichen-isolated strains CM6244, CM6246, CM6247.

### Genome-wide relatedness

Hybrid full-genome sequencing was implemented to gain a broad understanding of these isolates. This produced high-quality gapless assemblies. The N50 values for CM6241, CM6244, CM6246, and CM6247 were 5.16, 5.22, 6.15, and 5.41, respectively. The L50 value was 1 for all isolates. Coverage for these was 221x, 44x, 287x, and 413x, respectively (Table 2).

Using these sequences, we first calculated average nucleotide identity (ANI) using FastANI[48]. This was done using an existing database of *Methylobacterium spp.* compiled by Leducq et al.[24] with the addition of our four isolate genomes. Lichen and soil isolates CM6241, CM6244, and CM6247 were closely related to the strains Leaf91 and Leaf86, sharing >97% ANI, with the nearest characterized species being *M. bullatum* (∼91% ANI)[61]. Leaf89 and Leaf91 are novel, uncharacterized isolates collected from the leaves of *Arabidopsis* thaliana and share 99% ANI[62]. Additionally, we found that CM6246 was closely related to a strain named WL64 (∼98% ANI), with the nearest characterized species being *M. mesophilicum* (∼94% ANI)[14]. WL64 is another novel isolate from the wheat phyllosphere and lacks characterization beyond genomics[63]. Together, this suggests that these strains represent unique taxa and confirms that strains were residents of *Methylobacterium* subgroups D and A (Fig. 1, S1).

**Figure 1.**
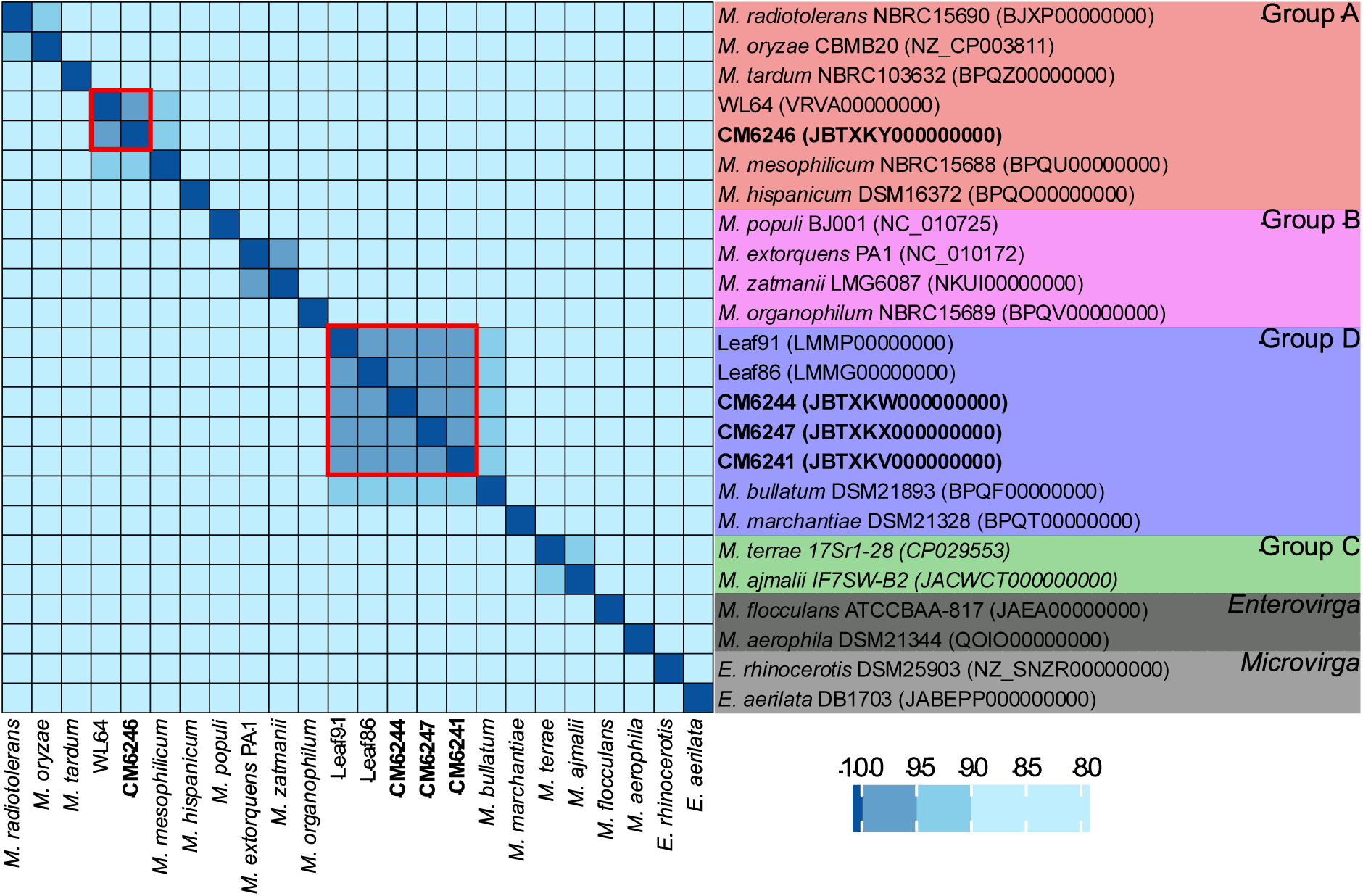
ANI heatmap of isolates from this study and closely related species. Red boxes are placed around groups that should be considered unique species based on a 95% ANI threshold. Four shades of blue were used to indicate distinct ANI levels in pairwise comparisons (>90%, >95%, >99% and 100% ANI). Color steps are shown in the bottom right panel. Rows and columns were clustered according to the order they appear in the core genome phylogeny. All species genomes used were the type strain genomes, except for *M. extorquens* PA1, Leaf91, Leaf86, and WL64.

We next performed digital DNA-DNA hybridization using GGDC 3.0 against the closest related species to confirm ANI results[21]. We found that the hybridization values for all strains were below 70%, which indicates unique species[21], [64] (Table 1). Specifically, hybridization for group D strains compared to the nearest neighbor, *M. bullatum,* ranged from 38.9-39.20%. CM6246 and WL64 ranged from 54.90-55.00% when compared to *M. mesophilicum*. Strains shown to be closely related through ANI also showed high dDDH values (>70%) with each other (Table S1).

**Table 1.**
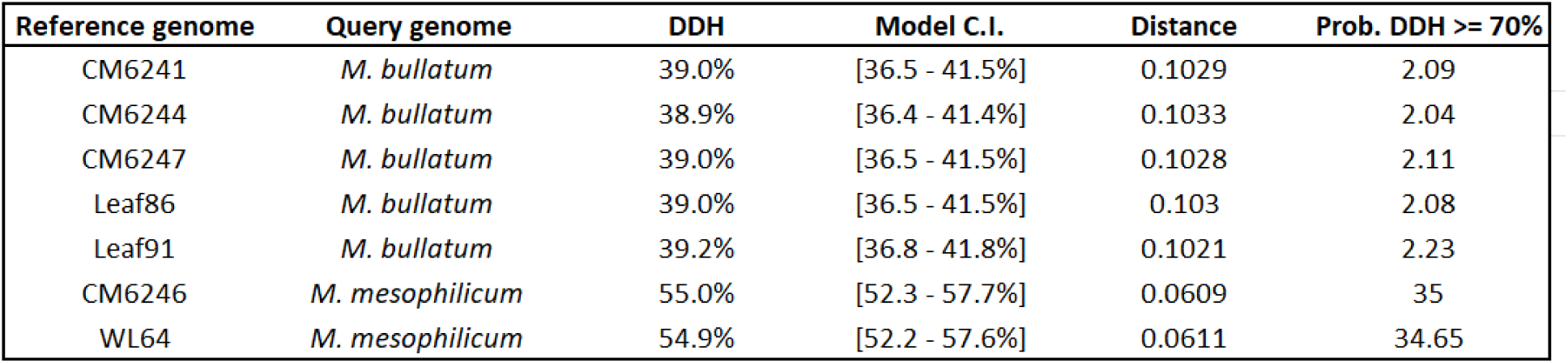
Digital-DNA-DNA-Hybridization results. DDH results are shown for equation 2 (*d_4_*) as recommended by DSMZ. DDH, digital DNA-DNA hybridization. Model C.I., the model confidence interval, two values are given because the confidence interval is asymmetric. The genomes of *M. bullatum and M. mesophilicum* are the type strain genomes used in Figures 1 and 2.

### Core genome phylogeny

To provide a reliable and accurate phylogeny, we used a core genome tree, since traditional 16S rRNA phylogenies have been shown to be misleading at the genus and species resolution level[25]. We constructed and aligned core genomes using Roary[52], from which we obtained a total of 55 core genes contained in ≥90% of genomes. These core genomes were processed using a partitioned analysis and 2000 bootstraps. We found that isolates CM6241, CM6244, CM6247, along with Leaf86 and Leaf91, laid within group D, forming a monophyletic group apart from *M. bullatum*. Additionally, CM6246 and WL64 formed a monophyletic group within group A, with *M. mesophilicum* as the closest relative (Fig. 2). From this tree, we found that we recovered the broad phylogeny of the genus that had been previously described (i.e. Group C being basal to all groups, and group D being basal to both Group A and B)[25]. Overall, these data show strains from group D and group A have unique monophyly, as would be expected based on ANI and dDDH.

**Figure 2.**
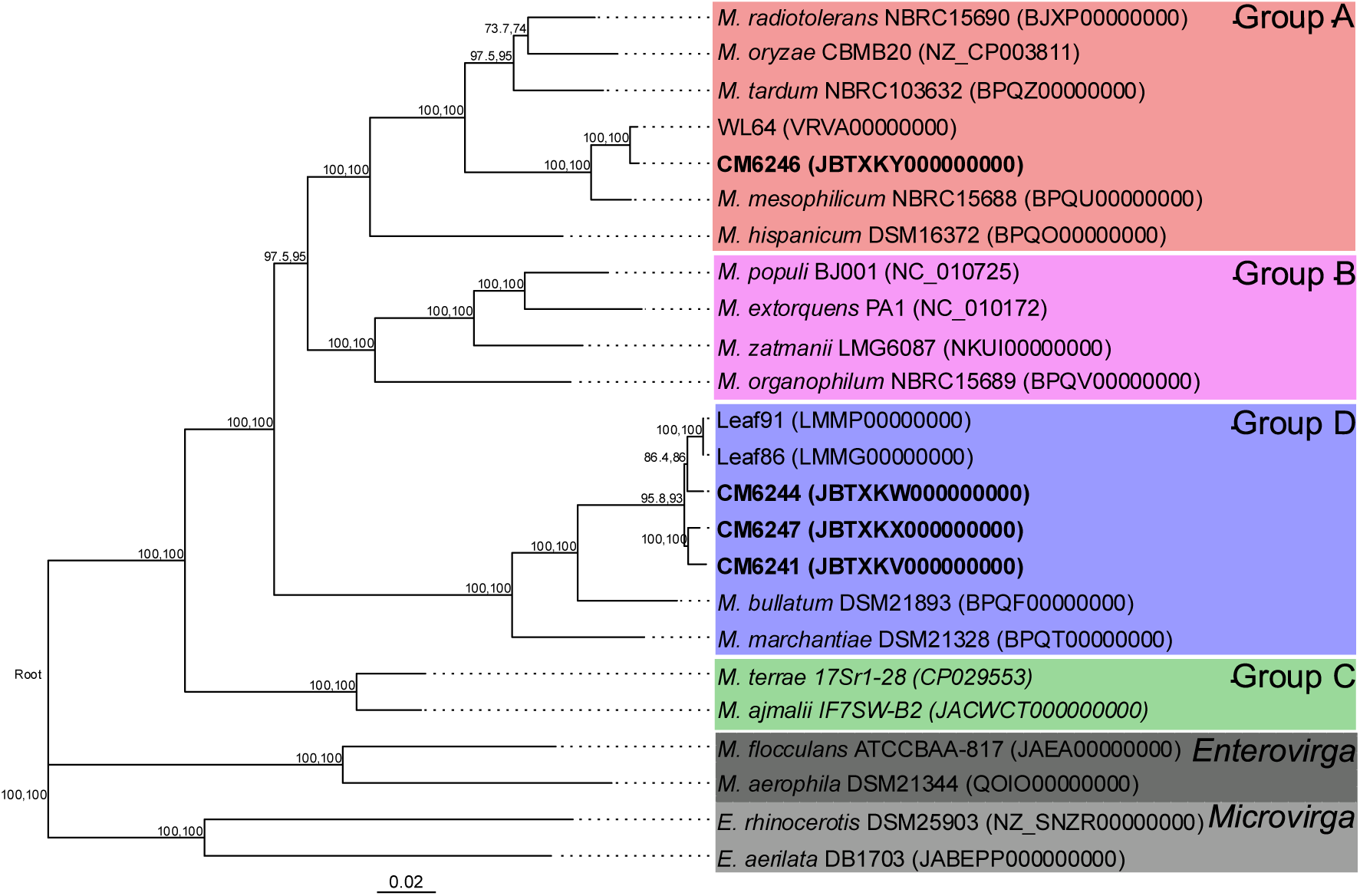
A core genome phylogenetic tree constructed from 55 core genes using IQ-TREE. All species genomes are the type strains except for *M. extorquens* PA1, Leaf86, Leaf91, and WL64. Isolates from this study (in bold) cluster into groups D and A, as would be expected based on ANI and dDDH, forming monophyletic groups. All genomes were annotated *de novo* using RASTtk in BV-BRC and the core genomes were compiled using Roary. Core genes are present in ≥90% of genomes. *Microvirga* and *Enterovirga* were used as the outgroup. Bootstrap support is shown at each node: the first number indicates UFboot support from 2000 iterations, and the second number indicates SH-aLRT support from 2000 iterations. A scale bar is given in the bottom center, indicating the relative divergence time as nucleotide substitutions per site.

### Genome Features

Using Bakta annotation and QUAST, we identified genomic features and assembly statistics (Table 2). We found that the genome size of our three group D isolates was similar, as was the GC content. Isolates CM6244 and CM6247 had 4 copies of the 5S, 16S, and 23S rRNA, while CM6241 and CM6246 had 5 copies. The total number of tRNAs ranged from 60 to 69 across the four isolates. Previously discovered strains Leaf89, Leaf91, and WL64 also showed similar GC content (except for Leaf89, which had much higher G+C content) and genome size to related isolates but had far fewer annotated rRNA and tRNA genes. Overall, the genome size of the group D genomes was slightly larger than *M*. *bullatum* and tended to have a lower GC content. Similar results were also seen with CM6246 and WL64, although G+C content was approximately the same as *M. mesophilicum*. In terms of raw CDS these isolates also appear unique, sharing sets of genes with each other that are missing in *M. bullatum*, or outright having a larger CDS over the entire genome, as is the case with CM6246, WL64 compared with M. mesophilicum (Fig S2, genes as annotated with RASTtk).

**Table 2.** Genomic features of isolates from this study, closely related isolates, and species type strains. CDS, Coding sequences. tRNA genes, summed tRNA-coding genes annotated. rRNA genes, sum of all rRNA genes annotated (5s, 16s, 23s). Average coverage, combined coverage from ONT and Illumina sequences or coverage as reported in NCBI. Genome features for Leaf89, and 91 are based on the NCBI GenBank genome summaries and PGAP annotations. *M. bullatum* (*M. bull*)*, and M mesophilicum* (*M. meso*) are based on the type strains NCBI GenBank genome summaries and PGAP annotations. All strain data gathered from NCBI correspond to the same strains in the Leducq et al. dataset[24]. Taxa: 1: CM6241, CM6244, CM6246, and CM6247, NCBI accessions JBTXKV000000000, JBTXKW000000000, JBTXKY000000000, and JBTXKX000000000, this study. Leaf89 and Leaf 91, NCBI accession LMMG00000000 and LMMP00000000, Bai et al.[62], 2: *M. bullatum* NCBI accession BPQF0000000, Hoppe et al. [61], 3: WL64, NCBI accession VRVA00000000 Zervas et al. [63], 4: *M. mesophilicum,* NCBI accession BPQU00000000 Austin and Goodfellow[14]

| **Parameter** | **CM6241** | **CM6244** | **CM6247** | **Leaf89<sup>1</sup>** | **Leaf91<sup>1</sup>** | ***M. bull<sup>2</sup>*** | **CM6246** | **WL64<sup>3</sup>** | ***M. meso<sup>4</sup>*** |
|---|---|---|---|---|---|---|---|---|---|
| Genome size (bp) | 5205106 | 5221291 | 5688800 | 5005286 | 5260378 | 4956045 | 6545329 | 6909724 | 5902708 |
| G+C mol% | 65.9% | 65.9% | 64.4% | 69.5% | 65.9% | 67.0% | 68.7% | 68.5% | 69.2% |
| CDS | 4847 | 4874 | 5502 | 4435 | 4730 | 4658 | 6335 | 6784 | 5538 |
| rRNA genes | 15 | 12 | 12 | 3 | 3 | 3 | 15 | 9 | 3 |
| tRNA genes | 69 | 60 | 64 | 44 | 47 | 46 | 60 | 51 | 61 |
| Contigs | 2 | 1 | 9 | 119 | 52 | 54 | 3 | 359 | 220 |
| N50 | 5157024 | 5221291 | 5412220 | 341500 | 231600 | 206168 | 6146541 | 48800 | 131100 |
| Avg. coverage | 221x | 44x | 413x | 300x | 300x | 204x | 287x | 38x | 42x |

### Physiology and chemotaxonomy

Utilization of carbon sources was determined by spreading culture onto MP agar containing the substrate of interest. CM6246 grew on xylose and showed weak growth on vanillate at the end of 2 weeks, contrasting with *M. mesophilicum,* which cannot use xylose. Xylose growth aligned with genomic information on this isolate, as it contains nearly all the genes in the Weimberg pathway[65](Fig S3). No other strains utilized sugars or aromatics (Table 3).

Maximum growth rates on malate, succinate, and ethanol, in addition to the single carbon compounds methanol and methylamine were determined using plate readers. CM6246 did not show growth on ethanol or methylamine. Growth on succinate and malate was weak. No growth was observed on methanol in the given time range; however, weak growth was noted during isolation. Notably, CM6246’s relative, *M. mesophilicum*, was not observed to have an issue with methanol growth[14]. All other isolates grew well on the tested substrates, except for CM6247, which could not grow on ethanol. The poorest growth was seen on ethanol across all isolates. Genetically similar isolates showed significant differences in maximum growth rate (Fig. 3, p < 0.05). CM6247 had significantly lower growth rates in all conditions compared with CM6241. CM6244 generally shared similar growth rates with CM6241 but was significantly slower in methanol (p < 0.01). Growth rates for CM6246 were not calculated due to slow growth preventing it from reaching the exponential phase. Growth rates were also not calculated for methylamine due to the extended lag for most strains, preventing many from reaching exponential growth before the end of 125 hours (Fig S4).

All strains were capable of growth on Reasner’s 2A broth (R2A). Notably, CM6246 showed a vast improvement in growth and final OD compared to any other minimal media or substrate tested beforehand (Fig S5.). Additionally, CM6141, CM6244, and CM6247 showed weak growth accompanied by exacerbated clumping while growing on Luria-Bertani broth (LB), except for CM6246, which did not grow.

In addition to maximum growth rate and substrate use, we measured pH tolerance, assayed catalase and oxidase activity and performed Gram staining to further characterize the strains. The growth tolerance at different pH levels was tested in R2A broth using pH steps of 1, from pH 4-10[66]. All strains were neutrophilic and grew at pH 6 or 7, with no growth observed above or below these values (Fig S5). Notably, this pH range is narrower than would be expected of the Group D isolates, given the stated range for *M. bullatum* (pH 5.5-8)[61]. All isolates showed strong catalase and oxidase activity (Table 3). All isolates also stained Gram negative using a classic Gram strain (Table 3). All isolates were motile, determined by observing motility halos in a semi-solid agar medium containing 3.75 mM succinate and confirmed by wet mount microscopy (Fig S6).

Fatty acid composition was determined using a flame ionization detection and confirmed using GC-MS. The major fatty acid for all isolates was 18:1 ω7c (relative abundance 79.8-90.5%). The second and third most abundant fatty acids were C16:1 ω7c (1.1-7.5%) and C18:0 (5.5-6.1%). CM6246 was distinct from the other three isolates with its composition being higher in 18:1 ω7c and lower in C16:1 ω7c (table S2). When comparing the isolates to their nearest related species, fatty acid profiles had minor differences (table S2).

Overall, we find these isolates are unique in terms of either substrate use or pH tolerance when compared to the closest related species.

**Figure 3.**
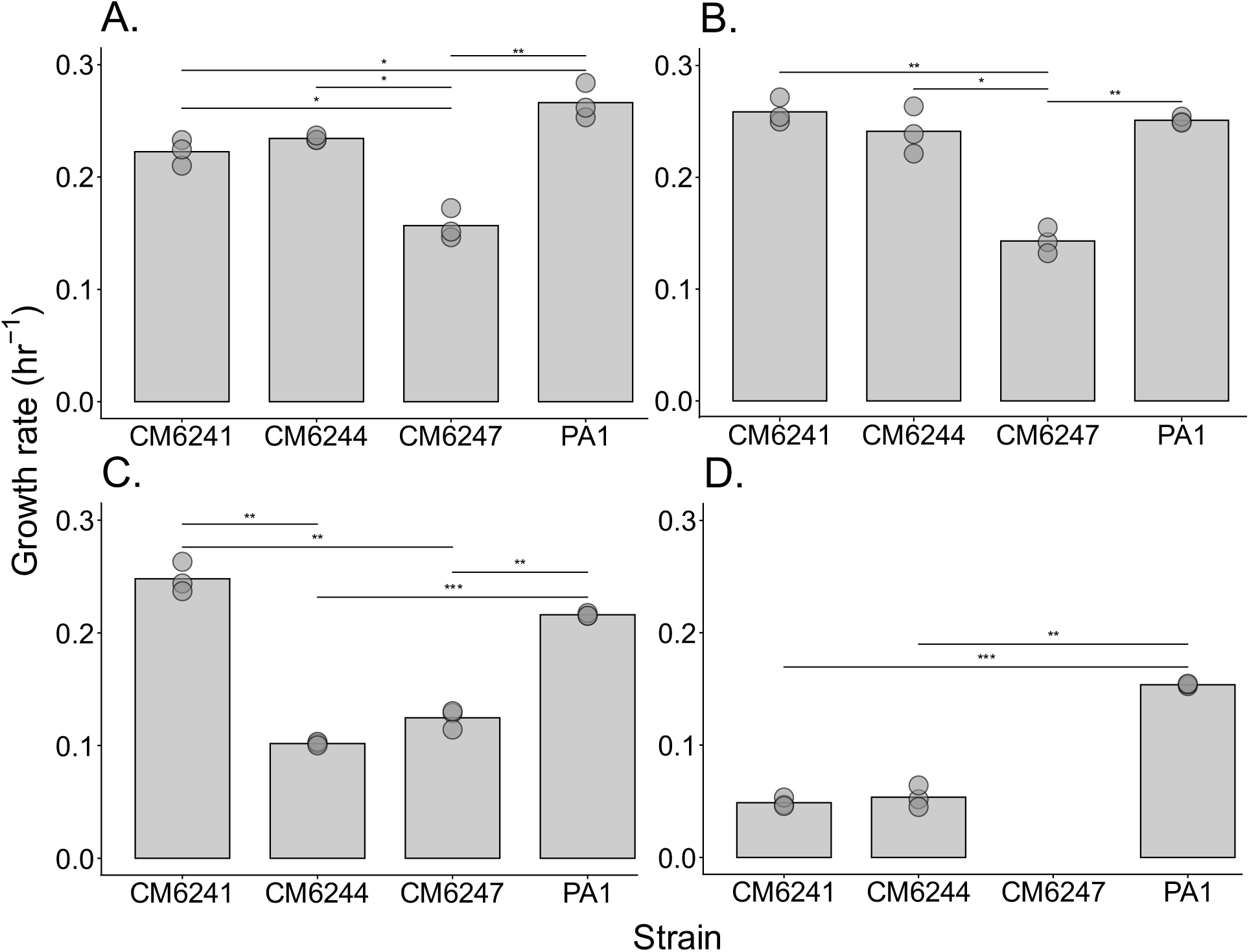
Maximum growth rates by isolate, three replicates each. Gray dots represent replicates; bar heights are the mean maximum growth rate (hr^-1^). *M. extorquens* PA1 is given as a control. CM6246 was excluded as it never achieved exponential growth. (A) Growth rates at 3.75 mM succinate. (B) Growth at 3.75 mM malate. (C) Growth at 15 mM methanol. (D) Growth at 7.5 mM ethanol. Significance values are provided as calculated based on a two-sample student’s t-test. Values were adjusted using Benjamini-Hochberg adjustment. Thresholds are: ‘*’, p = 0.05, ‘**’, p = 0.01, ‘***’, p = 0.001, insignificant comparisons are not shown.

**Table 3.**
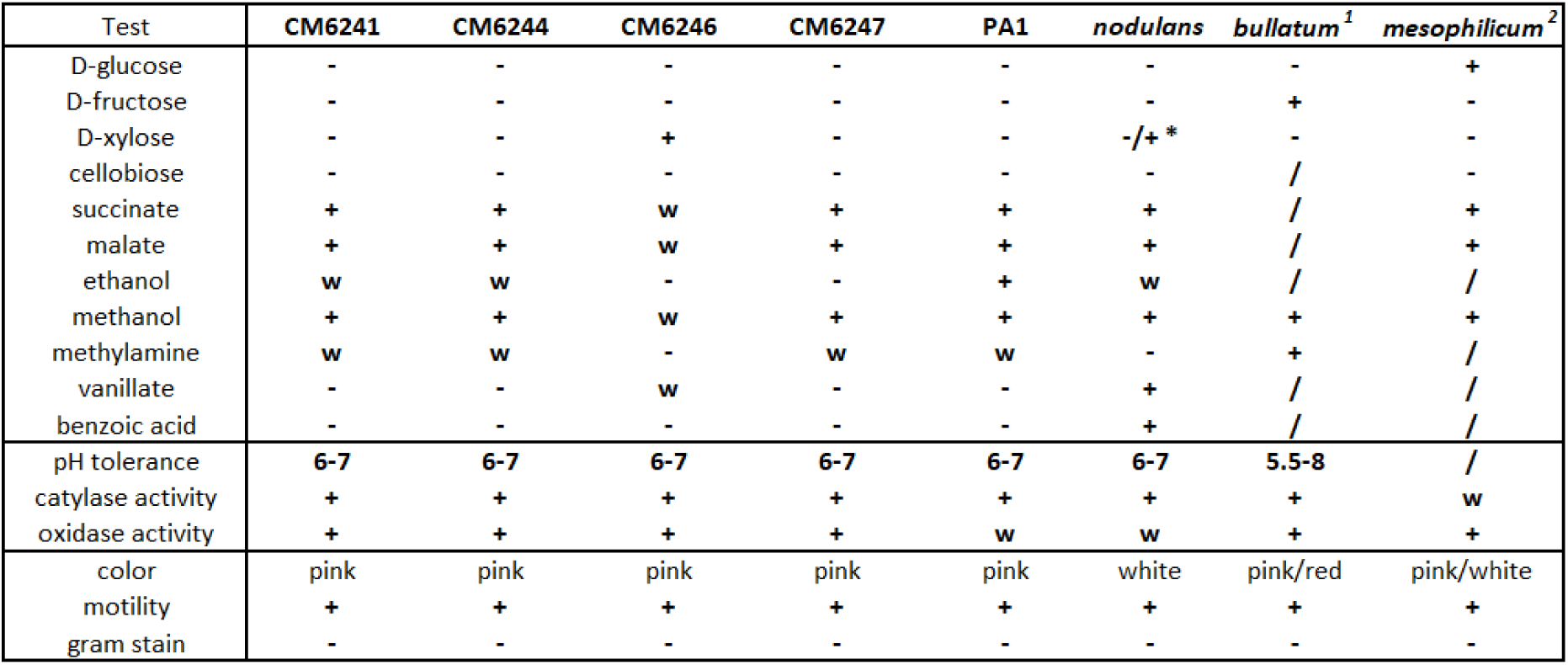
Summary of physiological parameters. +, positive, -, negative, w, weakly positive, /, not tested (or unavailable), -/+, undetermined. *M. nodulans* was used as a positive control for vanillate and benzoic acid. *M. extorquens* PA1 was used as a positive and negative control where applicable. Taxa: CM6241-CM6247, isolates from this study. PA1 (*M. extorquens*) and *M. nodulans*, data collected in this study. 1: *M. bullatum* Hoppe et al.[61]*, 2: M mesophilicum, Austin and Goodfellow*[14]. \**M. nodulans* was previously shown to grow on xylose but this was not observed during our test.

| Test | **CM6241** | **CM6244** | **CM6246** | **CM6247** | **PA1** | ***nodulans*** | ***bullatum*<sup>*1*</sup>** | ***mesophilicum*<sup>*2*</sup>** |
|---|---|---|---|---|---|---|---|---|
| D-glucose | **-** | **-** | **-** | **-** | **-** | **-** | **-** | **+** |
| D-fructose | **-** | **-** | **-** | **-** | **-** | **-** | **+** | **-** |
| D-xylose | **-** | **-** | **+** | **-** | **-** | **-/+ \*** | **-** | **-** |
| cellobiose | **-** | **-** | **-** | **-** | **-** | **-** | **/** | **-** |
| succinate | **+** | **+** | **w** | **+** | **+** | **+** | **/** | **+** |
| malate | **+** | **+** | **w** | **+** | **+** | **+** | **/** | **+** |
| ethanol | **w** | **w** | **-** | **-** | **+** | **w** | **/** | **/** |
| methanol | **+** | **+** | **w** | **+** | **+** | **+** | **+** | **+** |
| methylamine | **w** | **w** | **-** | **w** | **w** | **-** | **+** | **/** |
| vanillate | **-** | **-** | **w** | **-** | **-** | **+** | **/** | **/** |
| benzoic acid | **-** | **-** | **-** | **-** | **-** | **+** | **/** | **/** |
| pH tolerance | **6-7** | **6-7** | **6-7** | **6-7** | **6-7** | **6-7** | **5.5-8** | **/** |
| catylase activity | **+** | **+** | **+** | **+** | **+** | **+** | **+** | **w** |
| oxidase activity | **+** | **+** | **+** | **+** | **w** | **w** | **+** | **+** |
| color | pink | pink | pink | pink | pink | white | pink/red | pink/white |
| motility | **+** | **+** | **+** | **+** | **+** | **+** | **+** | **+** |
| gram stain | **-** | **-** | **-** | **-** | **-** | **-** | **-** | **-** |

## Discussion

We have isolated four distinct members of the genus *Methylobacterium* from the lichen *Bryoria fuscescens* and the surrounding soil of a Ponderosa pine. By using a polyphasic approach, we effectively characterized and classified these isolates.

It is generally accepted that the threshold for classifying strains as part of the same species is an ANI value >95% [48], [67], [68], and dDDH values >70% [50], [64]. We have found that the discussed isolates fall below these cutoffs compared with their neighboring species. They also have a well-supported core-genome phylogeny showing these isolates form monophyletic groups. Additionally, we find unique physiological differences between our discovered strains and the closest related species, those being *M. bullatum* and *M. mesophilicum*[14], [61]. These data suggest that these isolates represent new species.

CM6246 is phylogenetically and genetically distinct from *M. mesophilicum* (Fig 1. and 2. Table 1 and 2). It forms a monophyletic group with *Methylobacterium* strain WL64 in subgroup A and has 94% ANI when compared with *M. mesophilicum.* Apart from genetic content, strain CM6246 can also be differentiated due to its poor affinity for methanol as a carbon source, its use of vanillate, and its strong growth on xylose (Table 3). It is further characterized by strong growth in R2A and inability to grow on LB (Fig. S5, Table 3). This may be due to trace vitamins from yeast extract in R2A, or the presence of organic acids such as pyruvate. Because this isolate was collected from a lichen, we hypothesize that good growth on only rich media or on xylose may indicate that this strain is a lichen symbiont and is provided with key metabolites *in vivo*.

Group D isolates CM6241, CM6244, and CM6247 were also found to be genetically and phylogenetically distinct, forming a monophyletic group apart from *M. bullatum*, with which they share ∼91% ANI (Fig. 1, Fig. 2). Despite genetic dissimilarity with this species, the only metabolic difference was lack of growth on D-fructose. Other differentiating features noted were light pink colonies and a neutral pH tolerance, whereas *M. bullatum* has red/pink colonies and a pH tolerance of 5.5-8 (Table 3).

Based on growth and genomic data, we find that the discussed isolates metabolize methylamine through the *N-*methylglutamate (NMG) pathway. *Methylobacterium* strains utilize methylamine using either methylamine dehydrogenase (MaDH) or the NMG pathway[69]. Out of these two, the NMG pathway tends to provide slower growth and a longer lag time when methylamine is used as a sole carbon source. *M. extorquens* PA1 has been shown to utilize the NMG pathway and lacks MaDH, while *M. extorquens* AM1 contains both[69]. By comparing our isolates with AM1 and PA1 we note the long lag time and slow growth of our isolates match PA1, indicating it is likely they lack MaDH and only have the NMG pathway. This conclusion is supported by the absence of the MaDH gene cluster, determined by individual BLAST searches for the three methylamine dehydrogenase subunits, *mauABC*.

We also note that, based on similar genome searches using Mash/MinHash, several other unclassified strains exist in the NCBI database that appear similar to our isolates (supplementary data set 1). We did not, however, examine these genomes further as this was outside the scope of this paper.

In this study, we provide quantitative growth data (maximum growth rate) for our isolates to provide a robust physiological description. However, this could not be used to assess uniqueness or similarity because this characterization method is not commonplace. Such information provides a useful starting place for future work involving recently discovered species.

Based on these phylogenetic and physiological results, we propose that the strains discussed represent two novel species in the genus *Methylobacterium*, in groups A and D.

This proposal includes strains CM6241, CM6244, CM6247, Leaf89, and Leaf91, belonging to *Methylobacterium palousense* sp. nov. with CM6244 as the type strain. Strains CM6246, and WL64 belonging to *Methylobacterium bryoriae* sp. nov. with CM6246 as the type strain.

### Species description for Methylobacterium palousense

*Methylobacterium palousense* (pa.lous.en’se. N.L. neut. adj. *palousense*, pertaining to Palouse, the geographic region of isolation, and the Native American tribe, the Palus).

Strains were originally isolated on MP containing methanol from the topsoil and the lichen *Bryoria fuscescens* around a *Ponderosa pine* stand in North Idaho, in addition to the phyllosphere of *Arabidopsis thaliana.* Cells are rod shaped (1.3-2.8x0.5-1.4 µm) and form light pink to pink colonies that are 1-1.25 mm in diameter after four days of growth at 30 °C on MP with 15 mM succinate. They are also Gram stain negative, aerobic, rod shaped, motile, and biofilm forming. They can grow on R2A, and poorly on LB. Additionally, growth occurs on succinate, malate, methanol, methylamine, and ethanol when used as sole carbon sources. The pH tolerance is 6-7. Cells are catalase positive and oxidase positive. The major cellular fatty acids are 18:1 ω7c (79.8-81.8%), C16:1 ω7c (5.6-7.5%), and C18:0 (5.7-6.1%). This species resides in group D of the genus *Methylobacterium,* family Methylobacteriaceae. The type strain is CM6244^T^ (=DSM122948^T^ =INSERT ATCC ACCESSION^T^), with associated strains being CM6241, CM6247, Leaf89, and Leaf91. The G+C content of the type strain is 65.9 mol%. The whole genome sequence is available at DDBJ/ENA/GenBank under the accession JBTXKW000000000. The version described in this paper is version JBTXKW000000000.1. The 16S sequence is available at DDBJ/ENA/GenBank under the accession PZ168855. The WGS and 16S accession numbers for the other associated strains are as follows: JBTXKV000000000, PZ170496 (CM6241), JBTXKX000000000, PZ168827 (CM6247), LMML00000000 (Leaf 89, no 16S sequence), LMMP00000000 (Leaf 91, no 16S sequence).

### Species description of Methylobacterium bryoriae

*Methylobacterium bryoriae* (bry.o’ri.ae. N.L. gen. n. *bryoriae*, of the lichen genus *Bryoria*).

Strains were originally isolated from the lichen *Bryoria fuscescens* in North Idaho and the wheat phyllosphere, on MP agar, containing methanol. Cells are rod shaped (1.9-2.8x0.6-1.2 µm) and form light pink to pink colonies that are 0.5 mm in diameter following four days of growth at 30 °C on MP with 15 mM succinate. Colonies generally stick to the agar surface and do not disform when prodded. Colonies of various sizes form often following cryogenic preservation or liquid culture and occasionally take on a darker pink hue. Cells are gram strain negative, aerobic, rod shaped, motile, and biofilm forming. Cells can grow on R2A and cannot grow on LB. They show growth on methanol, succinate, malate, D-xylose, and weak growth on vanillate when used as sole carbon sources. The pH tolerance is 6-7. Cells are catalase positive and oxidase positive. The major cellular fatty acids are 18:1 ω7c (90.5%), C18:0 (5.5%), and C16:1 ω7c (1.8%). This species resides in group A, of the genus *Methylobacterium,* family Methylobacteriaceae. The type strain is CM6246^T^ (=DSM122979^T^ =INSERT ATCC ACCESSION^T^). The G+C content of the type strain is 68.7 mol%. The whole genome sequence is available at DDBJ/ENA/GenBank under the accession JBTXKY000000000. The version described in this paper is version JBTXKY000000000.1. The 16s sequence is available at DDBJ/ENA/GenBank under the ascension PZ168859. The WGS ascension number for the other member (strain WL64) of this species is VRVA00000000.

## Author Contributions

NMA, ABA, CJM, and LMC conceived and designed the experiments. NMA performed the experiments. NMA analyzed sequence data, including quality assessment and annotations. NMA and ABA performed ANI comparison analysis. KJA and NMA performed the core genome analysis and phylogenetic tree construction. NMA created tables and figures. All authors read and approved of the final manuscript.

## Acknowledgements

Research was carried out in the Marx and Udekwu laboratories at the University of Idaho. We thank Akshat Mall for his advice on figure construction and data handling. We thank everybody at the EMBER institute for assisting in sample collection, maintenance of the field site, and education on forest and climate science.

---

**Supplementary table 1.**
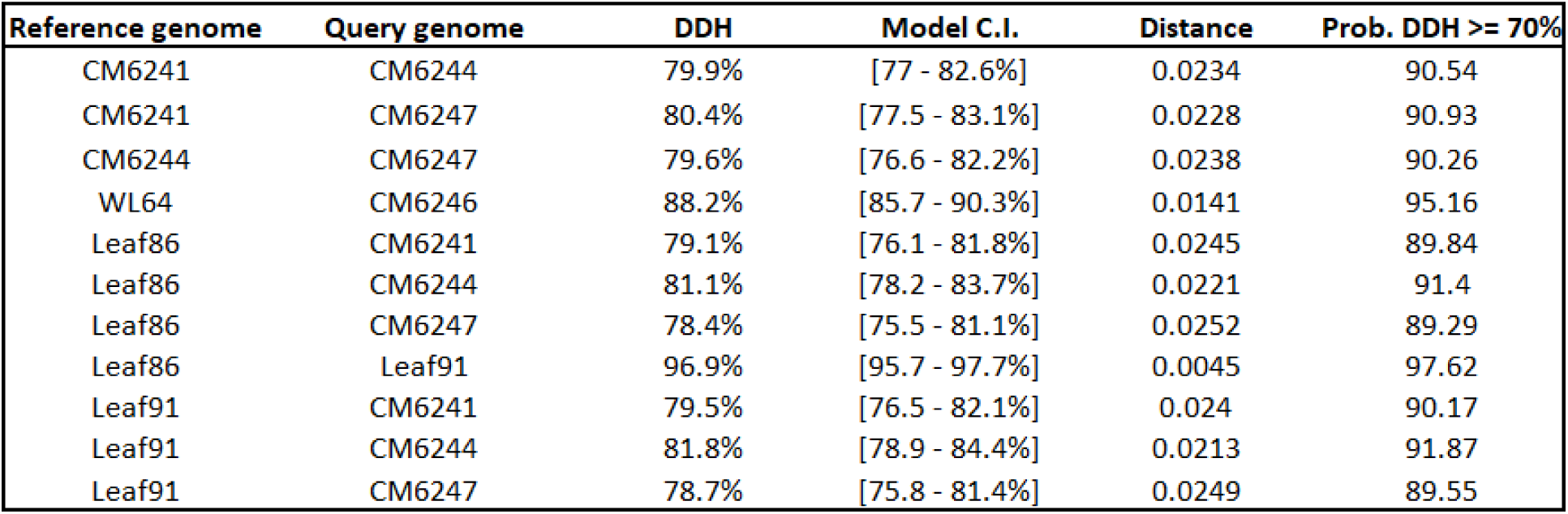
DDDH values between isolates in this study, Leaf86, Leaf91, and WL64 which shared high ANI which one another. Genomes which had high ANI, also had high dDDH values.

**Supplementary table 2.**
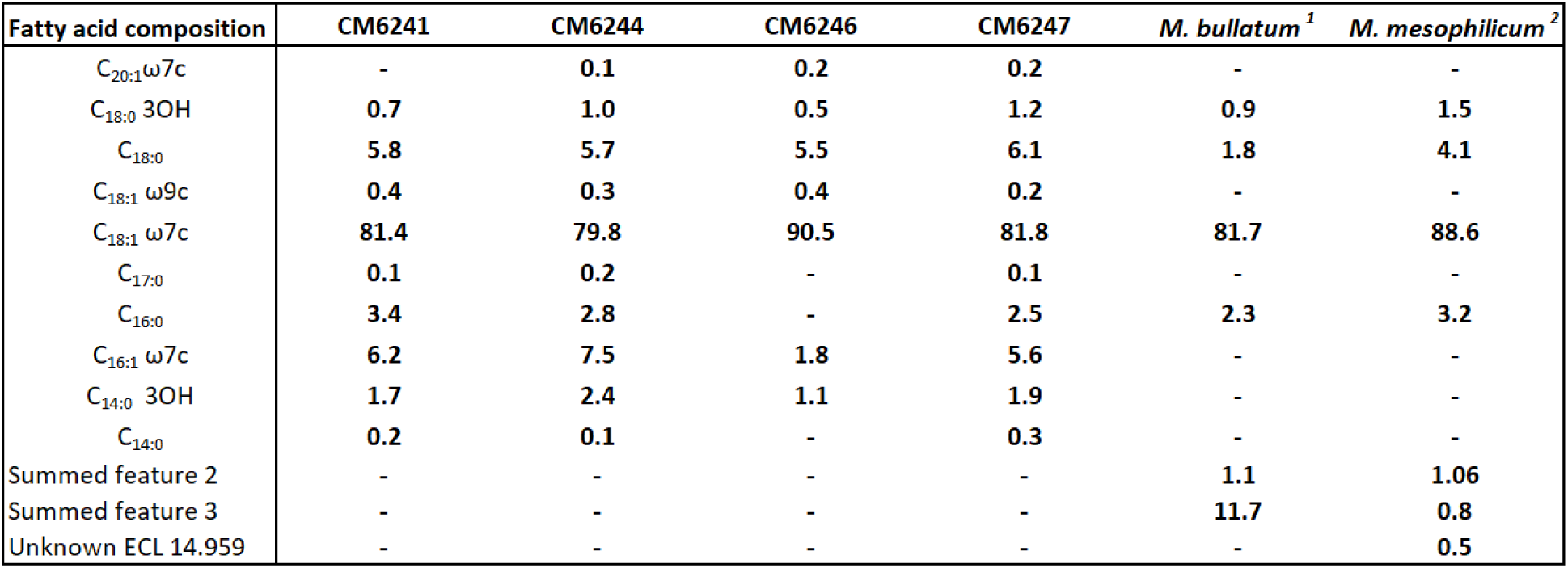
Relative abundance of fatty acids as reported by DSMZ. Features were re-normalized to exclude a 14:0 aldehyde. 1: All features for *M. bullatum* are as reported in Hoppe et al. [61] 2: All features for *M. mesophilicum* are as reported in Madhaiyan et al. [11]

**Supplementary figure 1.**
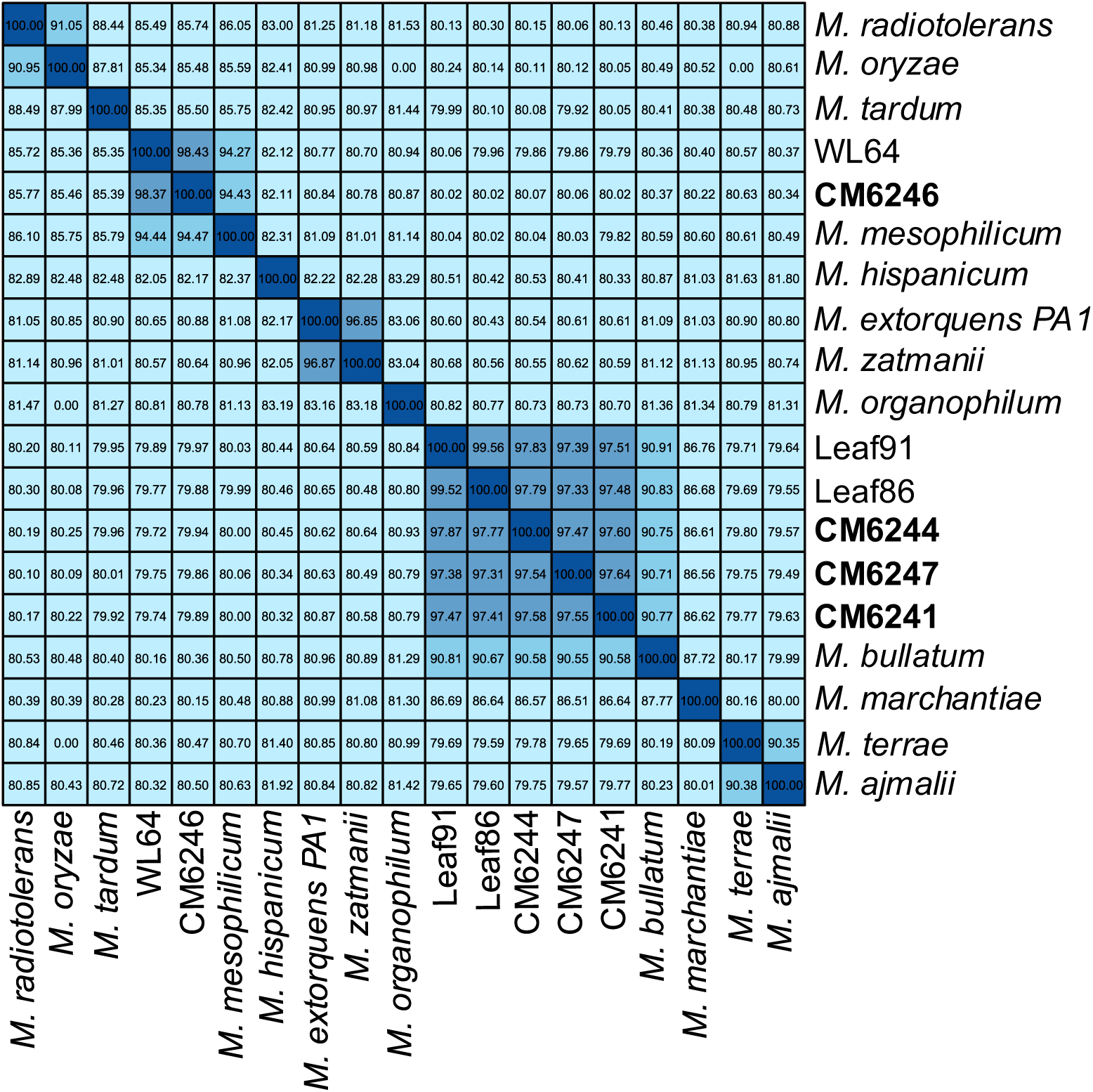
An Identical heatmap to figure 1, with ANI values incorporated.

**Supplementary figure 2.**
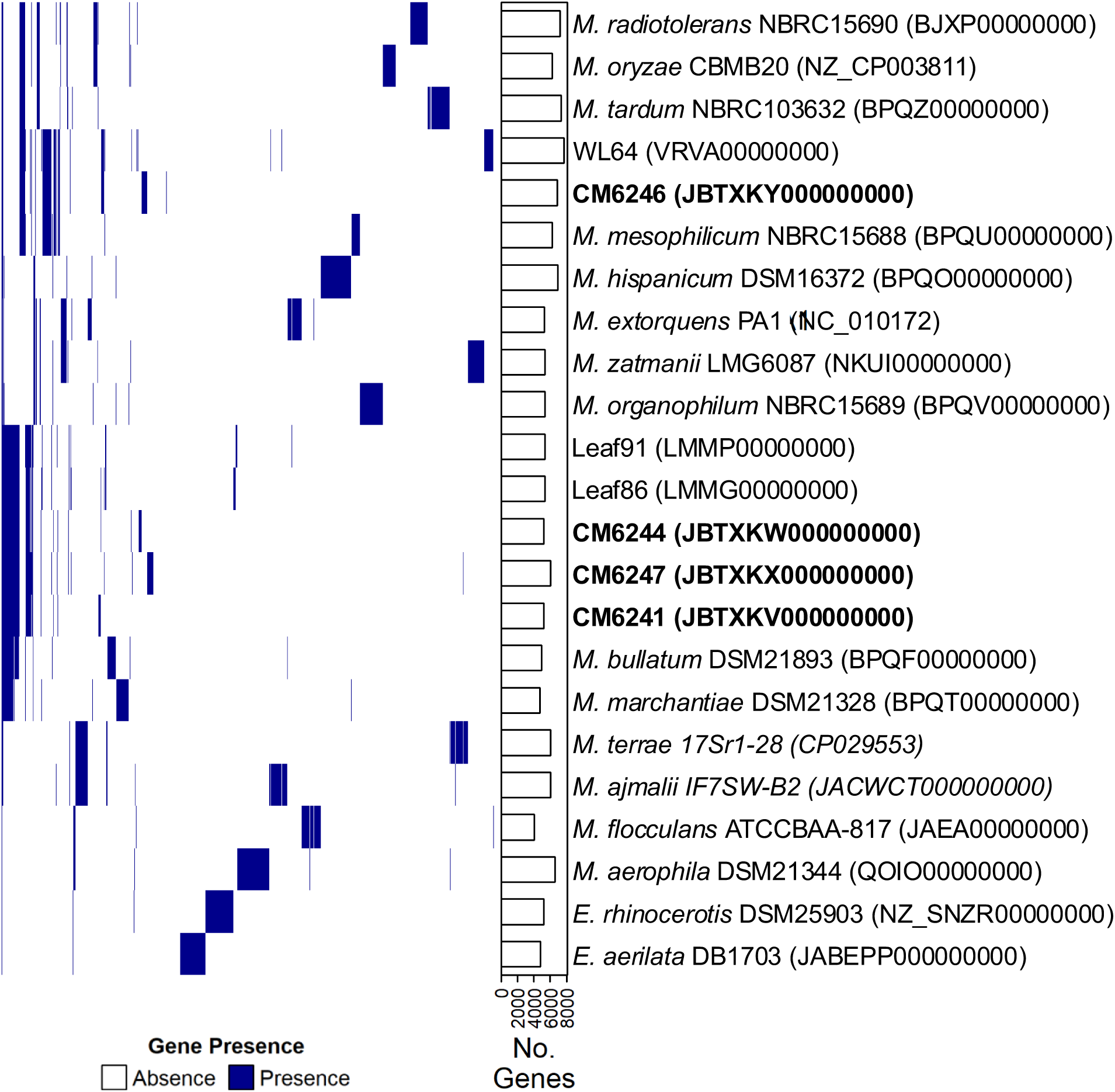
Presence/absence heat map of annotated genes from all genomes used in the core genome analysis, showing that the isolates discussed in this paper have many similar genes compared with *M. mesophilicum* or *M. bullatum*, but also have their own unique genes. Each instance of a gene in a genome is represented by a blue line. The total number of genes in each genome is given by the histogram next to genome names.

**Supplementary figure 3.**
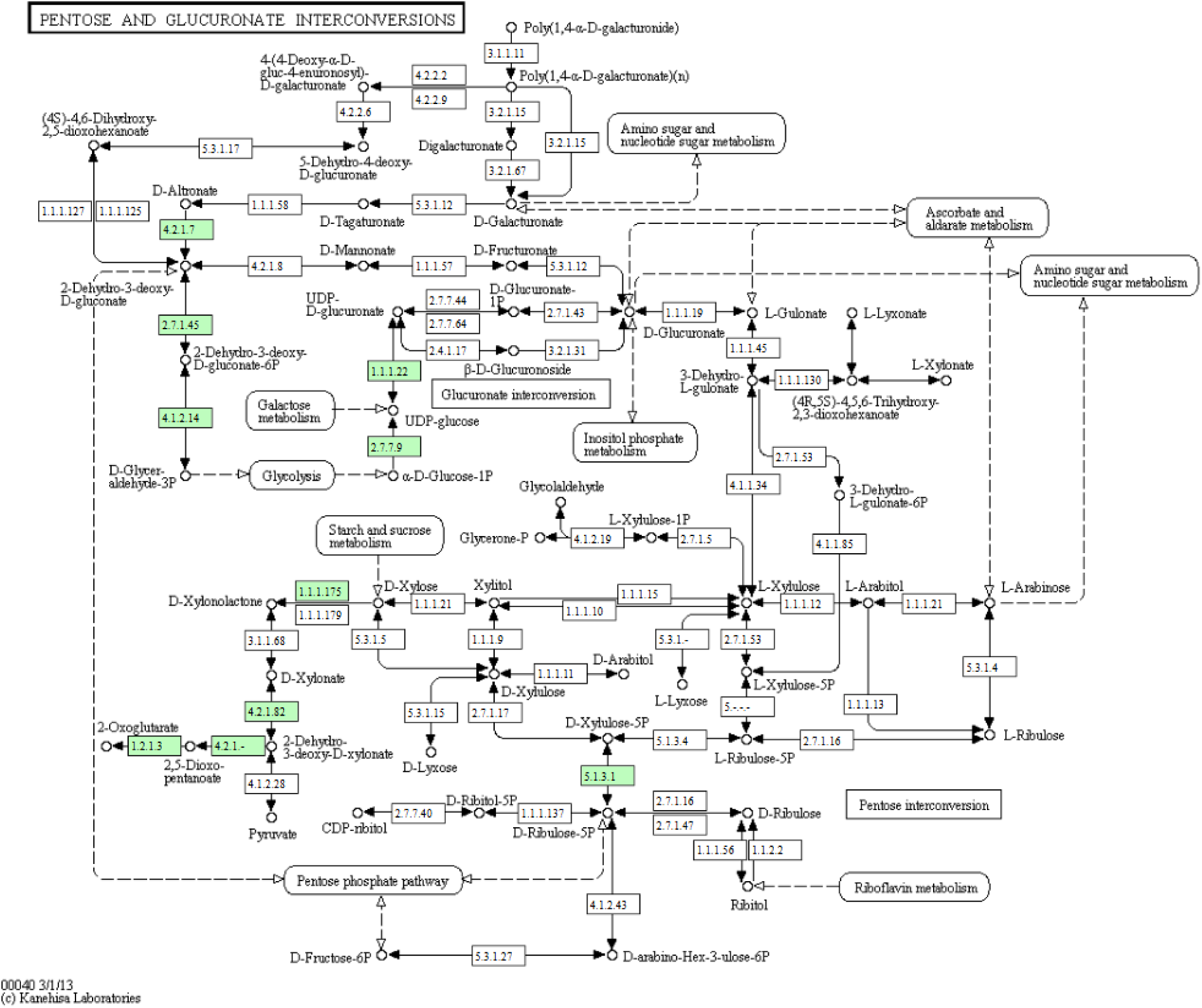
Kegg pathway map for isolate CM6246, obtained from the BV-BRC comparative systems tool. Highlighted boxes indicate the presence of a gene.

**Supplementary figure 4.**
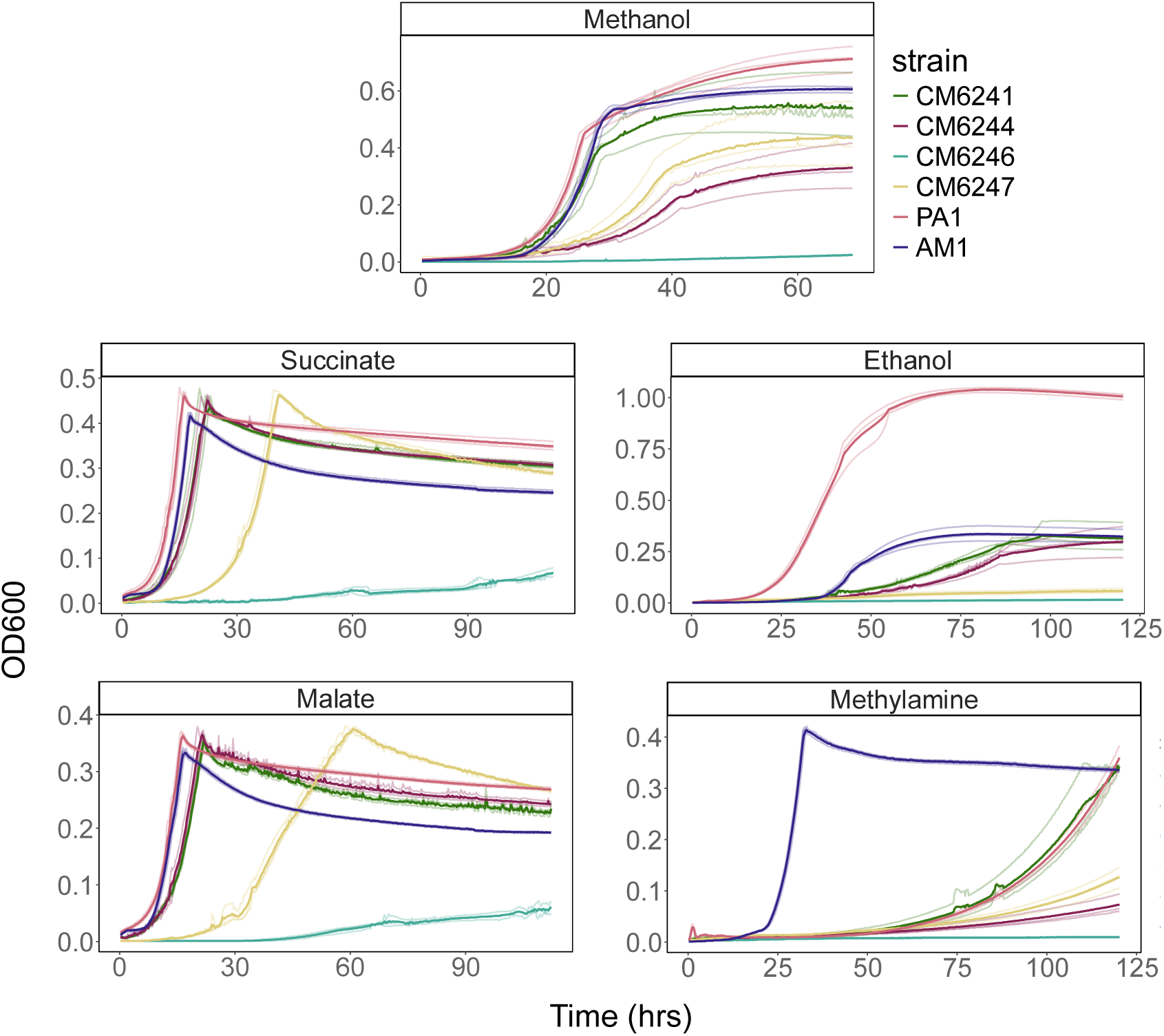
Growth curves of the four isolates at OD600. *M. extorquens* PA1 is given as a general positive control and *M. extorquens* AM1 is given as a control on methylamine.

**Supplementary figure 5.**
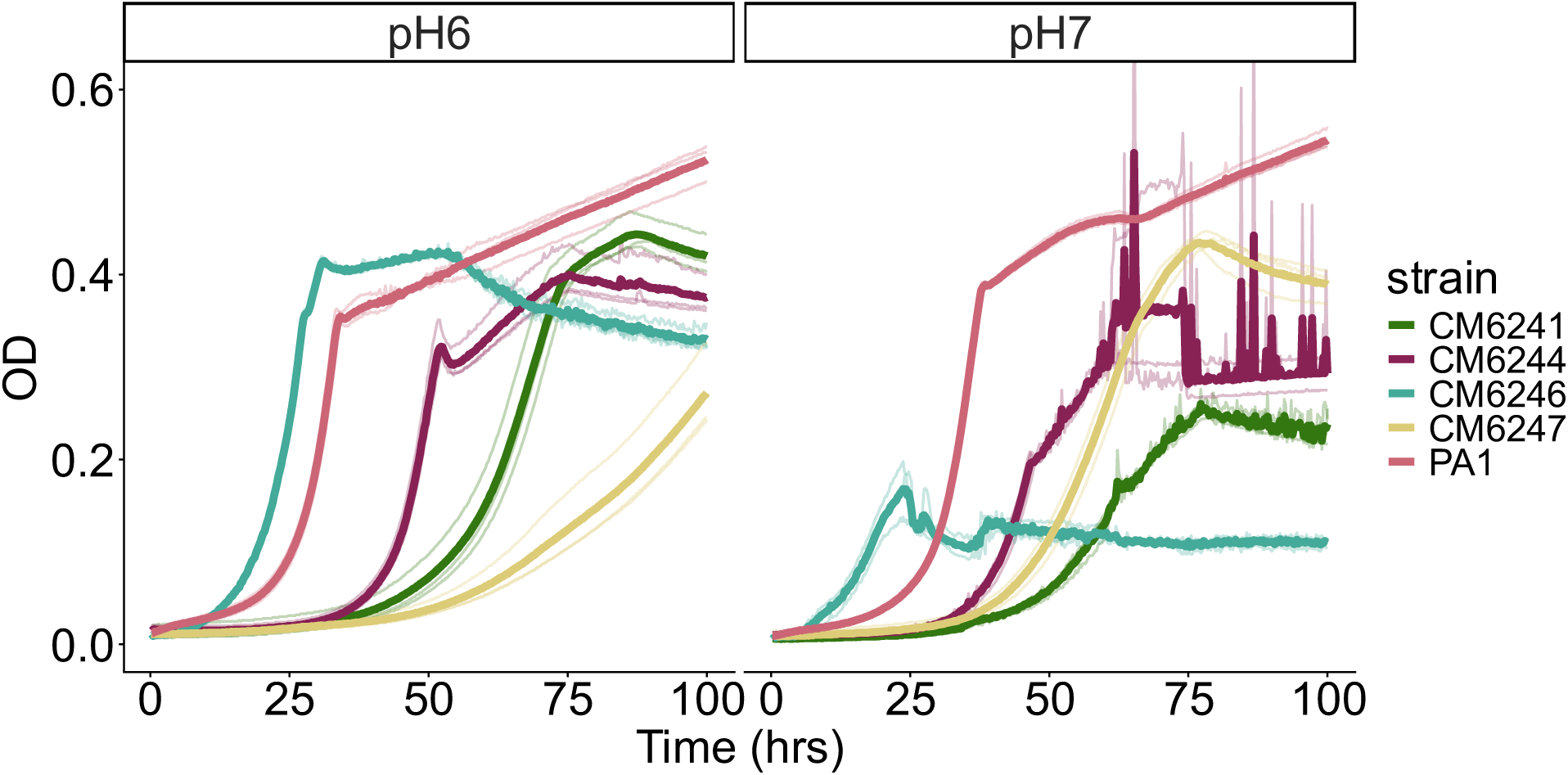
Growth curves of isolates at pH 6 and 7, showing that CM6244, CM6241 and CM6246 have a slightly acidic pH preference, and CM6247 has a neutral pH preference. Solid lines are the average of three replicates. Replicates are drawn in opaque lines of the same color.

**Supplementary figure 6.**
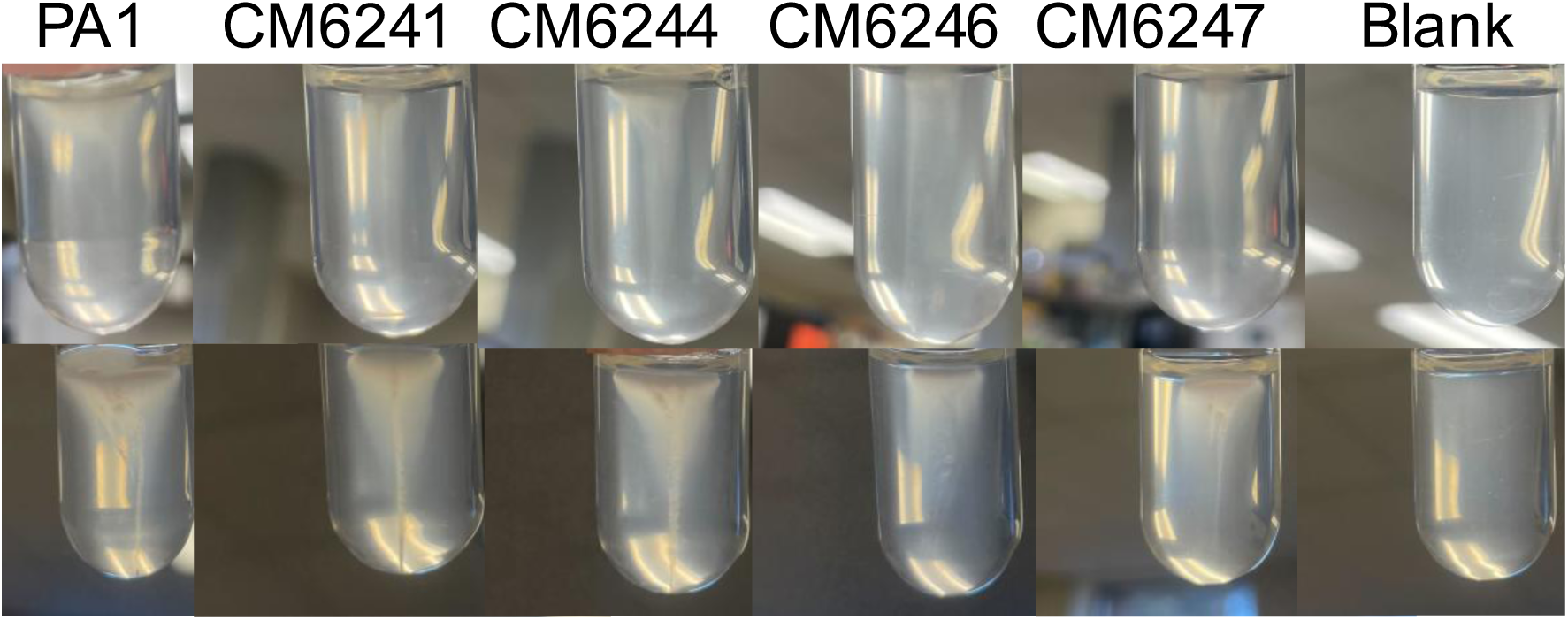
Semi-solid agar assay, showing the formation of a halo of motility for all strains. Top: 2 days of growth, Bottom: four days of growth.

