## Supplemental files for "*Methylobacterium palousense* sp. nov. *and Methylobacterium bryoriae* sp. nov., isolated from the lichen and soil of a temperate conifer forest"

| Reference genome | Query genome | DDH | Model C.I. | Distance | Prob. DDH >= 70% |
|---|---|---|---|---|---|
| CM6241 | CM6244 | 79.9% | [77 - 82.6%] | 0.0234 | 90.54 |
| CM6241 | CM6247 | 80.4% | [77.5 - 83.1%] | 0.0228 | 90.93 |
| CM6244 | CM6247 | 79.6% | [76.6 - 82.2%] | 0.0238 | 90.26 |
| WL64 | CM6246 | 88.2% | [85.7 - 90.3%] | 0.0141 | 95.16 |
| Leaf86 | CM6241 | 79.1% | [76.1 - 81.8%] | 0.0245 | 89.84 |
| Leaf86 | CM6244 | 81.1% | [78.2 - 83.7%] | 0.0221 | 91.4 |
| Leaf86 | CM6247 | 78.4% | [75.5 - 81.1%] | 0.0252 | 89.29 |
| Leaf86 | Leaf91 | 96.9% | [95.7 - 97.7%] | 0.0045 | 97.62 |
| Leaf91 | CM6241 | 79.5% | [76.5 - 82.1%] | 0.024 | 90.17 |
| Leaf91 | CM6244 | 81.8% | [78.9 - 84.4%] | 0.0213 | 91.87 |
| Leaf91 | CM6247 | 78.7% | [75.8 - 81.4%] | 0.0249 | 89.55 |

**Supplementary table 1.** DDDH values between isolates in this study, Leaf86, Leaf91, and WL64 which shared high ANI which one another. Genomes which had high ANI, also had high dDDH values.

| Fatty acid composition | CM6241 | CM6244 | CM6246 | CM6247 | *M. bullatum* [1] | *M. mesophilicum* [2] |
|---|---|---|---|---|---|---|
| $C_{20:1}ω7c$ | - | 0.1 | 0.2 | 0.2 | - | - |
| $C_{18:0}$ 3OH | 0.7 | 1.0 | 0.5 | 1.2 | 0.9 | 1.5 |
| $C_{18:0}$ | 5.8 | 5.7 | 5.5 | 6.1 | 1.8 | 4.1 |
| $C_{18:1}$ ω9c | 0.4 | 0.3 | 0.4 | 0.2 | - | - |
| $C_{18:1}$ ω7c | 81.4 | 79.8 | 90.5 | 81.8 | 81.7 | 88.6 |
| $C_{17:0}$ | 0.1 | 0.2 | - | 0.1 | - | - |
| $C_{16:0}$ | 3.4 | 2.8 | - | 2.5 | 2.3 | 3.2 |
| $C_{16:1}$ ω7c | 6.2 | 7.5 | 1.8 | 5.6 | - | - |
| $C_{14:0}$ 3OH | 1.7 | 2.4 | 1.1 | 1.9 | - | - |
| $C_{14:0}$ | 0.2 | 0.1 | - | 0.3 | - | - |
| Summed feature 2 | - | - | - | - | 1.1 | 1.06 |
| Summed feature 3 | - | - | - | - | 11.7 | 0.8 |
| Unknown ECL 14.959 | - | - | - | - | - | 0.5 |

**Supplementary table 2.** Relative abundance of fatty acids as reported by DSMZ. Features were re-normalized to exclude a 14:0 aldehyde.

1: All features for *M. bullatum* are as reported in Hoppe et al. [61]

2: All features for *M. mesophilicum* are as reported in Madhaiyan et al. [11]

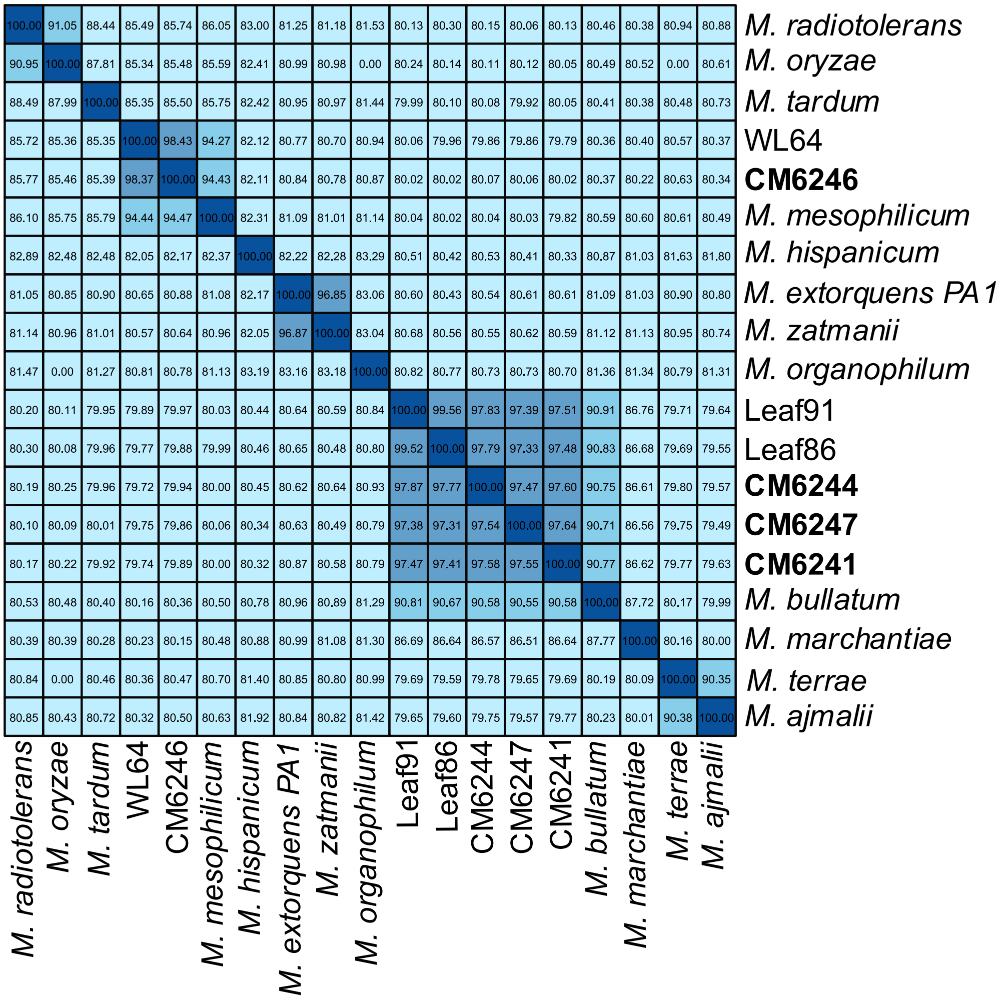

| *M. radiotolerans* | *M. oryzae* | *M. tardum* | WL64 | CM6246 | *M. mesophilicum* | *M. hispanicum* | *M. extorquens PA1* | *M. zatmanii* | *M. organophilum* | Leaf91 | Leaf86 | CM6244 | CM6247 | CM6241 | *M. bullatum* | *M. marchantiae* | *M. terrae* | *M. ajmalii* | |
|---|---|---|---|---|---|---|---|---|---|---|---|---|---|---|---|---|---|---|---|
| 100.00 | 91.05 | 88.44 | 85.49 | 85.74 | 86.05 | 83.00 | 81.25 | 81.18 | 81.53 | 80.13 | 80.30 | 80.15 | 80.06 | 80.13 | 80.46 | 80.38 | 80.94 | 80.88 | *M. radiotolerans* |
| 90.95 | 100.00 | 87.81 | 85.34 | 85.48 | 85.59 | 82.41 | 80.99 | 80.98 | 0.00 | 80.24 | 80.14 | 80.11 | 80.12 | 80.05 | 80.49 | 80.52 | 0.00 | 80.61 | *M. oryzae* |
| 88.49 | 87.99 | 100.00 | 85.35 | 85.50 | 85.75 | 82.42 | 80.95 | 80.97 | 81.44 | 79.99 | 80.10 | 80.08 | 79.92 | 80.05 | 80.41 | 80.38 | 80.48 | 80.73 | *M. tardum* |
| 85.72 | 85.36 | 85.35 | 100.00 | 98.43 | 94.27 | 82.12 | 80.77 | 80.70 | 80.94 | 80.06 | 79.96 | 79.86 | 79.86 | 79.79 | 80.36 | 80.40 | 80.57 | 80.37 | WL64 |
| 85.77 | 85.46 | 85.39 | 98.37 | 100.00 | 94.43 | 82.11 | 80.84 | 80.78 | 80.87 | 80.02 | 80.02 | 80.07 | 80.06 | 80.02 | 80.37 | 80.22 | 80.63 | 80.34 | **CM6246** |
| 86.10 | 85.75 | 85.79 | 94.44 | 94.47 | 100.00 | 82.31 | 81.09 | 81.01 | 81.14 | 80.04 | 80.02 | 80.04 | 80.03 | 79.82 | 80.59 | 80.60 | 80.61 | 80.49 | *M. mesophilicum* |
| 82.89 | 82.48 | 82.48 | 82.05 | 82.17 | 82.37 | 100.00 | 82.22 | 82.28 | 83.29 | 80.51 | 80.42 | 80.53 | 80.41 | 80.33 | 80.87 | 81.03 | 81.63 | 81.80 | *M. hispanicum* |
| 81.05 | 80.85 | 80.90 | 80.65 | 80.88 | 81.08 | 82.17 | 100.00 | 96.85 | 83.06 | 80.60 | 80.43 | 80.54 | 80.61 | 80.61 | 81.09 | 81.03 | 80.90 | 80.80 | *M. extorquens PA1* |
| 81.14 | 80.96 | 81.01 | 80.57 | 80.64 | 80.96 | 82.05 | 96.87 | 100.00 | 83.04 | 80.68 | 80.56 | 80.55 | 80.62 | 80.59 | 81.12 | 81.13 | 80.95 | 80.74 | *M. zatmanii* |
| 81.47 | 0.00 | 81.27 | 80.81 | 80.78 | 81.13 | 83.19 | 83.16 | 83.18 | 100.00 | 80.82 | 80.77 | 80.73 | 80.73 | 80.70 | 81.36 | 81.34 | 80.79 | 81.31 | *M. organophilum* |
| 80.20 | 80.11 | 79.95 | 79.89 | 79.97 | 80.03 | 80.44 | 80.64 | 80.59 | 80.84 | 100.00 | 99.56 | 97.83 | 97.39 | 97.51 | 90.91 | 86.76 | 79.71 | 79.64 | Leaf91 |
| 80.30 | 80.08 | 79.96 | 79.77 | 79.88 | 79.99 | 80.46 | 80.65 | 80.48 | 80.80 | 99.52 | 100.00 | 97.79 | 97.33 | 97.48 | 90.83 | 86.68 | 79.69 | 79.55 | Leaf86 |
| 80.19 | 80.25 | 79.96 | 79.72 | 79.94 | 80.00 | 80.45 | 80.62 | 80.64 | 80.93 | 97.87 | 97.77 | 100.00 | 97.47 | 97.60 | 90.75 | 86.61 | 79.80 | 79.57 | **CM6244** |
| 80.10 | 80.09 | 80.01 | 79.75 | 79.86 | 80.06 | 80.34 | 80.63 | 80.49 | 80.79 | 97.38 | 97.31 | 97.54 | 100.00 | 97.64 | 90.71 | 86.56 | 79.75 | 79.49 | **CM6247** |
| 80.17 | 80.22 | 79.92 | 79.74 | 79.89 | 80.00 | 80.32 | 80.87 | 80.58 | 80.79 | 97.47 | 97.41 | 97.58 | 97.55 | 100.00 | 90.77 | 86.62 | 79.77 | 79.63 | **CM6241** |
| 80.53 | 80.48 | 80.40 | 80.16 | 80.36 | 80.50 | 80.78 | 80.96 | 80.89 | 81.29 | 90.81 | 90.67 | 90.58 | 90.55 | 90.58 | 100.00 | 87.72 | 80.17 | 79.99 | *M. bullatum* |
| 80.39 | 80.39 | 80.28 | 80.23 | 80.15 | 80.48 | 80.88 | 80.99 | 81.08 | 81.30 | 86.69 | 86.64 | 86.57 | 86.51 | 86.64 | 87.77 | 100.00 | 80.16 | 80.00 | *M. marchantiae* |
| 80.84 | 0.00 | 80.46 | 80.36 | 80.47 | 80.70 | 81.40 | 80.85 | 80.80 | 80.99 | 79.69 | 79.59 | 79.78 | 79.65 | 79.69 | 80.19 | 80.09 | 100.00 | 90.35 | *M. terrae* |
| 80.85 | 80.43 | 80.72 | 80.32 | 80.50 | 80.63 | 81.92 | 80.84 | 80.82 | 81.42 | 79.65 | 79.60 | 79.75 | 79.57 | 79.77 | 80.23 | 80.01 | 90.38 | 100.00 | *M. ajmalii* |

**Supplementary figure 1.** An Identical heatmap to figure 1, with ANI values incorporated.

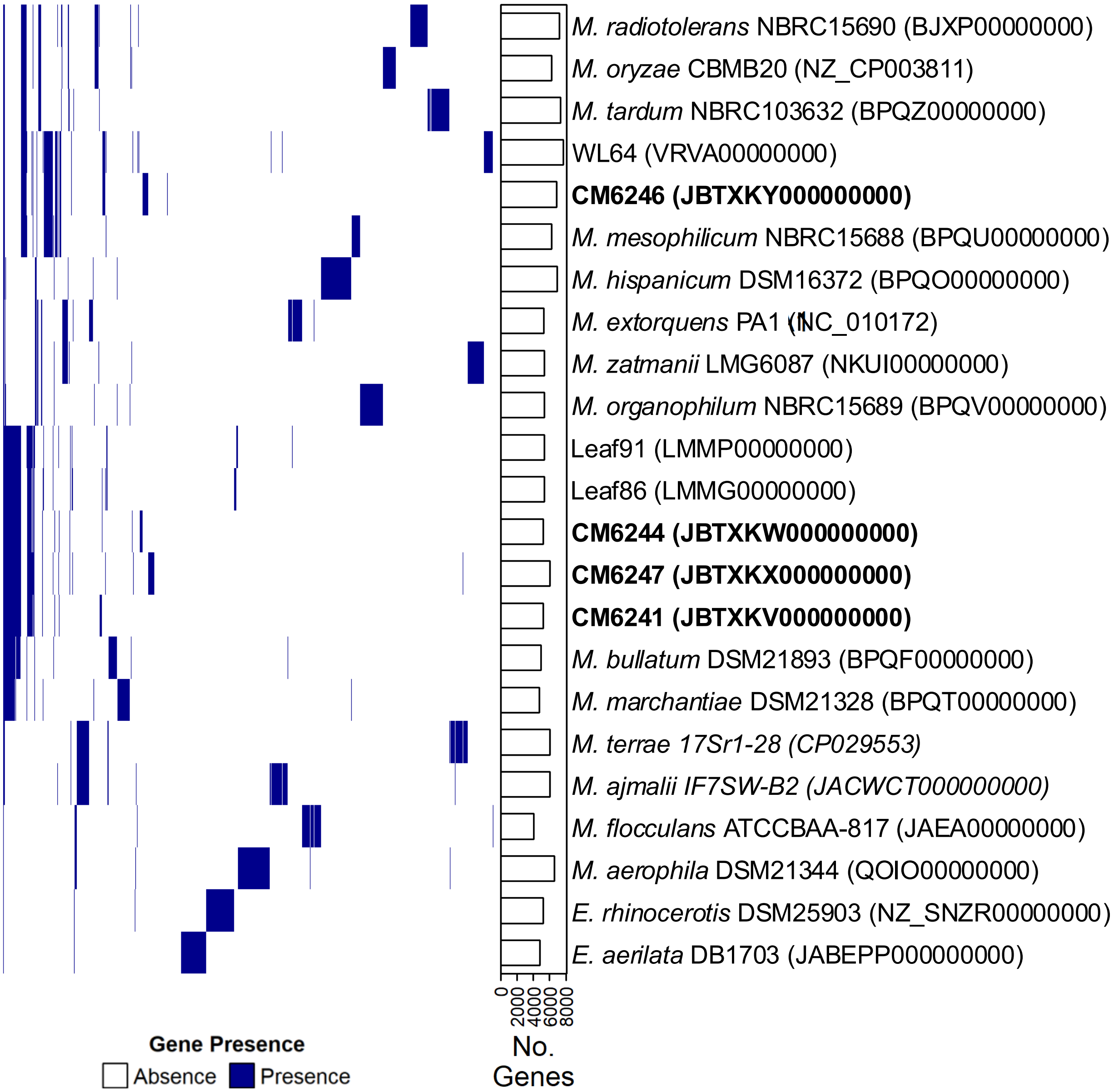


**Supplementary figure 2.** Presence/absence heat map of annotated genes from all genomes used in the core genome analysis, showing that the isolates discussed in this paper have many similar genes compared with *M. mesophilicum* or *M. bullatum*, but also have their own unique genes. Each instance of a gene in a genome is represented by a blue line. The total number of genes in each genome is given by the histogram next to genome names.

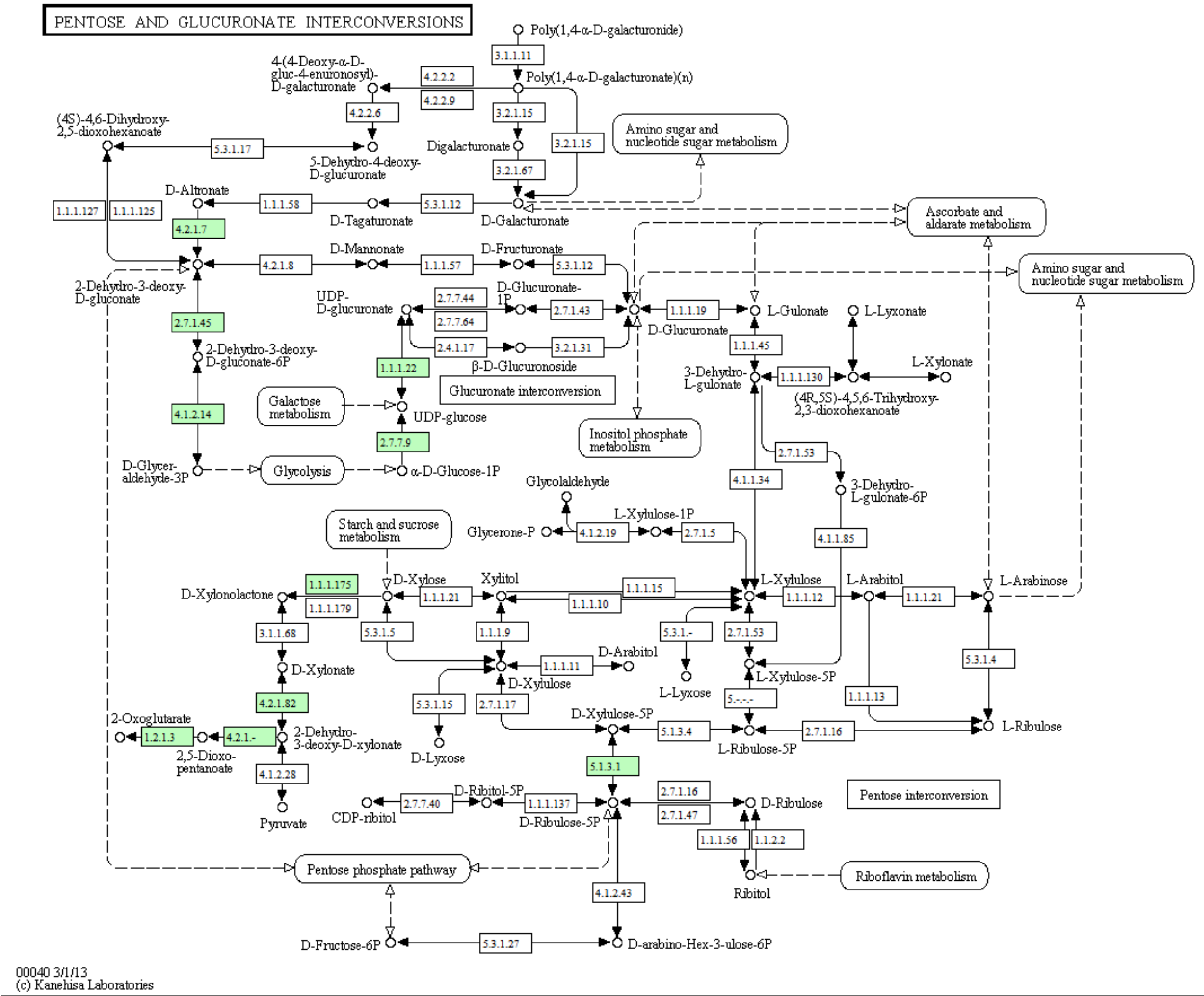



**Supplementary figure 3.** Kegg pathway map for isolate CM6246, obtained from the BV-BRC comparative systems tool. Highlighted boxes indicate the presence of a gen

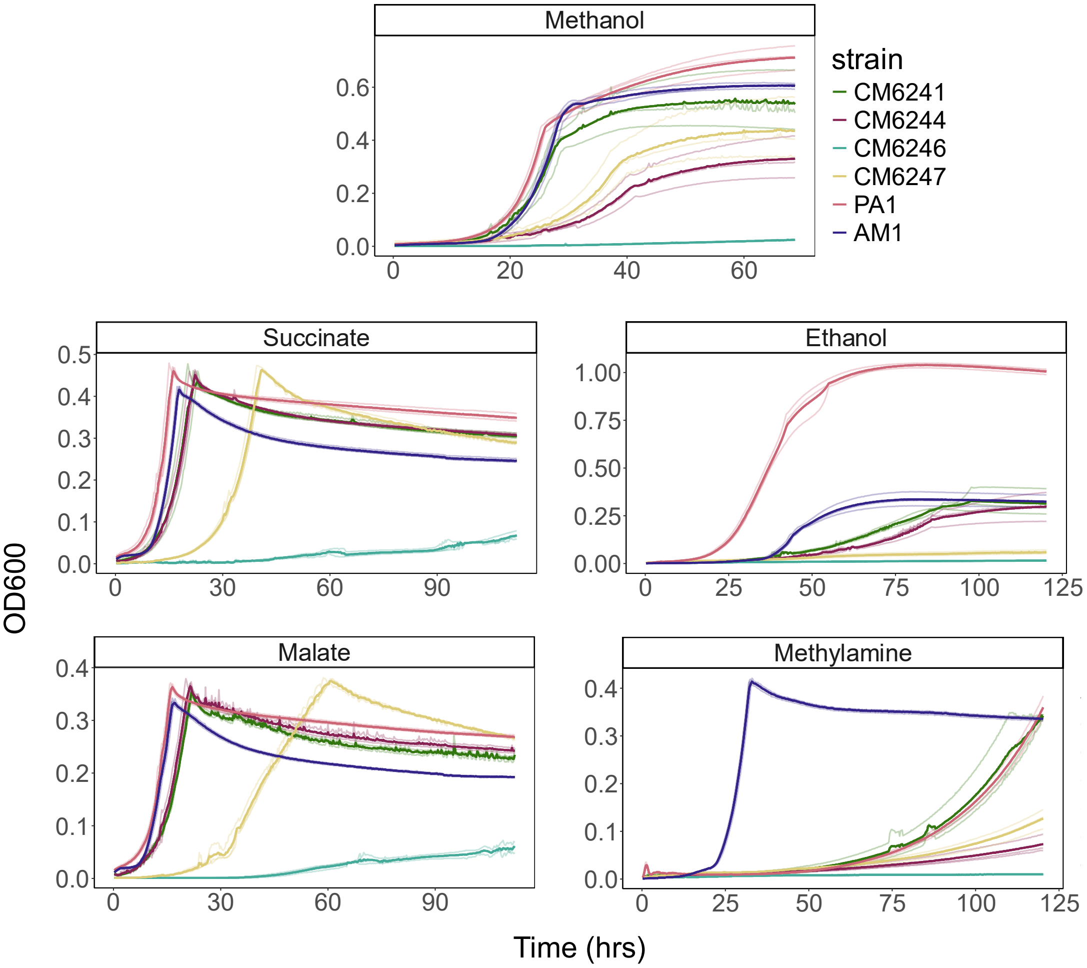


**Supplementary figure 4.** Growth curves of the four isolates at OD600. *M. extorquens* PA1 is given as a general positive control and *M. extorquens* AM1 is given as a control on methylamine.

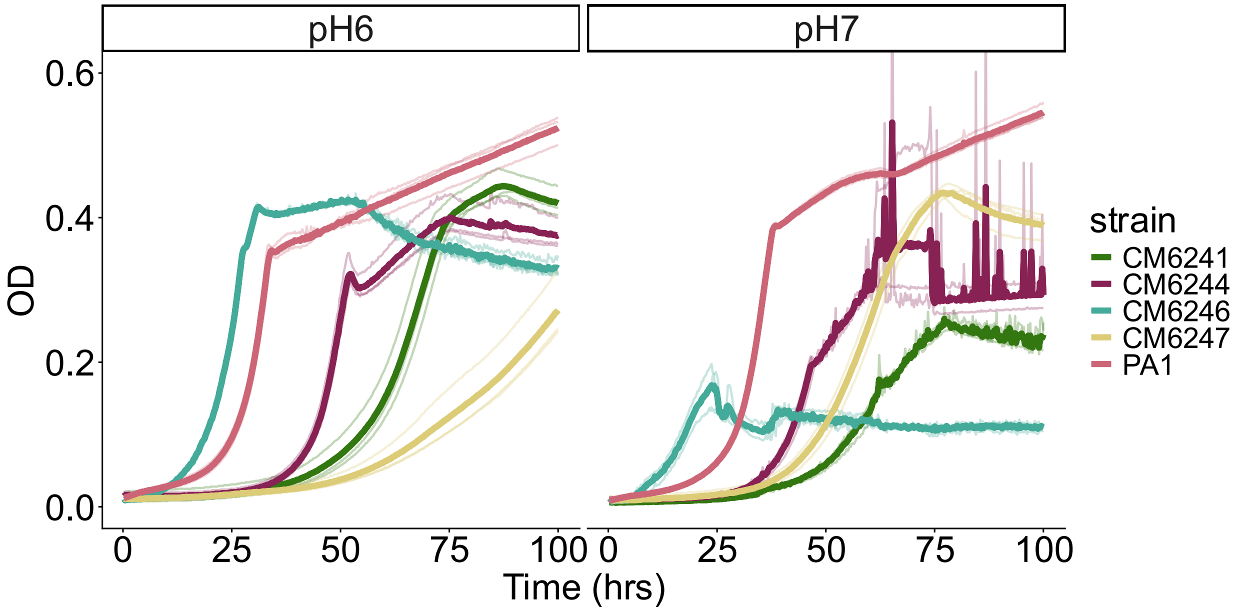


**Supplementary figure 5.** Growth curves of isolates at pH 6 and 7, showing that CM6244, CM6241 and CM6246 have a slightly acidic pH preference, and CM6247 has a neutral pH preference. Solid lines are the average of three replicates. Replicates are drawn in opaque lines of the same color.

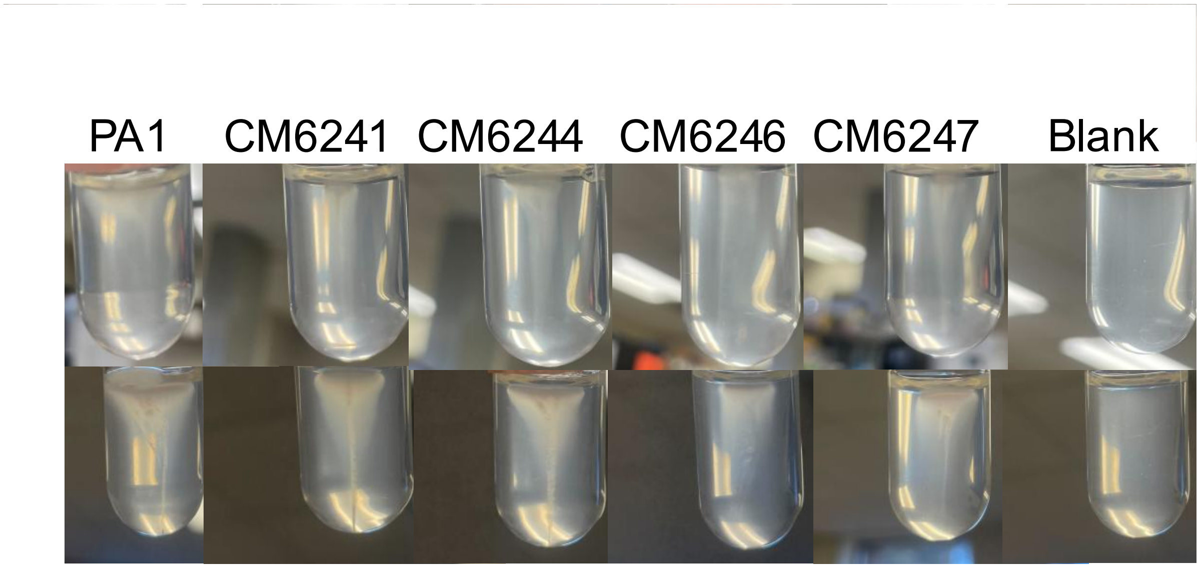


**Supplementary figure 6**. Semi-solid agar assay, showing the formation of a halo of motility for all strains. Top: 2 days of growth, Bottom: four days of growth.
